# Spatial mapping of colorectal cancer reveals conserved epithelial programs and immune niche architecture

**DOI:** 10.64898/2026.11.29.769901

**Authors:** Bianca C. Kern, Ahmet Sureyya Rifaioglu, Ning He, Chiara Sorini, Yuhao Chi, Nicola Gagliani, Christian Conrad, Srustidhar Das, Julio Saez-Rodriguez, Eduardo J. Villablanca

**Author notes:** These authors contributed equally to this work (Bianca C. Kern, Ahmet Sureyya Rifaioglu). Correspondence (B.C.K) and (E.J.V.).

## Abstract

Inflammation-driven colorectal cancer (CRC) arises within a regenerating mucosal environment in which reactive, dysplastic, and malignant epithelial states can be transcriptionally intertwined. Accurate and unsupervised delineation of tumor regions is essential for defining tumor-associated cellular niches, however, robust molecular markers that reliably identify these areas across varying environmental conditions remain lacking. This study integrated longitudinal and diet-perturbed models of CRC with single-cell and spatial transcriptomics (ST) to construct a comprehensive atlas of the entire murine colon during tumorigenesis. Spatial and single-cell transcriptomic analysis identified a conserved tumor-intrinsic epithelial transcriptional program across disease stages and dietary conditions. Cross-species analysis demonstrated that a subset of this program, including NOTUM, AXIN2, and NKD1, is conserved and specific to human tumor regions. By generating and deconvoluting a large-scale single-cell atlas of the murine intestine, we uncovered spatially segregated programs of recurrent immune-epithelial niches, involving IgA⁺ plasma cells, B cells, neutrophils, and macrophages across intratumoral, tumor-edge, or broader TME compartments. Together, these findings provide a spatially resolved framework of tumor-immune organization with implications for targeting niche-specific interactions in CRC.

## Introduction

The spatial organization of tissues into functionally distinct compartments is a defining feature of multicellular organisms. In cancer, the position of malignant epithelial cells relative to immune, stromal, and structural compartments directly influences how tumor microenvironments (TMEs) are interpreted [1], [2], [3], [4]. The definition of where tumors begin and end directly influences the identification of tumor-associated niches, the interpretation of cell-cell interactions, and the inference of spatially restricted biological processes. Increasing evidence from spatial profiling studies across cancer types demonstrates that immune composition, stromal programs, metabolic states, and therapeutic responses can differ substantially between tumor core and boundary regions [2]. Accurate delineation of tumor regions is therefore essential not only for tissue annotation but also for the reliable identification of the cellular ecosystems that govern tumor progression.

Recent advances in spatial transcriptomics (ST) have enabled the characterization of gene expression within intact tissues while preserving spatial context. These technologies are increasingly being used to map tumor ecosystems, identify cellular neighborhoods, and infer intercellular communication networks [4], [5], [6]. However, a major unresolved challenge is the lack of robust molecular features that consistently demarcate tumor regions across biological contexts. Spatially restricted fibroblast programs, immune-excluded regions, specialized boundary-associated cell states, and localized signaling interactions frequently emerge at the tumor margin and can only be identified when tumor boundaries are accurately resolved [2], [7], [8]. Consequently, the absence of condition-invariant markers limits reproducible spatial annotation, complicates comparisons across studies, and constrains our ability to systematically define tumor-associated niches.

This challenge is particularly pronounced in inflammation-driven tumorigenesis. Colitis-associated colorectal cancer (CRC) develops through repeated cycles of epithelial injury and regeneration that culminate in neoplastic transformation within a chronically inflamed tissue environment [9]. As a result, inflammatory, regenerative, dysplastic, and malignant epithelial states frequently coexist and often share overlapping transcriptional programs [10], [11], [12]. Distinguishing tumor tissue from surrounding reactive regions therefore remains difficult. While histopathological assessment remains the gold standard for tumor identification, identifying conserved molecular programs that robustly define malignant tissue irrespective of disease stage, tumor burden, or environmental perturbation would therefore provide a powerful framework for standardized spatial annotation and enable more accurate characterization of tumor-associated cellular niches.

Here, we integrated longitudinal and diet-perturbed murine models of colitis-associated CRC with ST and single-cell RNA sequencing (scRNAseq) to construct a comprehensive atlas of the murine colon during tumorigenesis. Through unbiased spatial analysis and single-cell integration, we identified a conserved tumor-associated epithelial transcriptional program enriched in malignant tissue regions across independent cohorts, disease stages and dietary conditions. Cross-species validation in human colorectal cancer confirmed the conservation of key tumor-restricted genes at near single-cell resolution. We further generated an large-scale intestinal single-cell reference atlas spanning healthy and tumor-bearing states to map mucosal immune-epithelial neighborhoods. Together, these findings provide a transferable molecular basis for unbiased tumor annotation and provide a spatially resolved view of immune organization during colorectal tumorigenesis.

## Results

### Longitudinal and diet-perturbed AOM-DSS models provided complementary frameworks of colorectal tumorigenesis

To investigate the molecular mechanisms driving colon tumor progression, we employed the Azoxymethane (AOM)-Dextran Sulphate Sodium (DSS) model of colitis-associated colorectal cancer (CRC). Briefly, mice were treated with carcinogenic AOM followed by repeated cycles of DSS to induce inflammation-driven tumorigenesis in the colon as previously described [13], [14]. To spatially resolve the transcriptional changes across the entire colon, we performed Visium (10X Genomics) ST on Swiss-rolled colon sections [15] from two complementary mouse cohorts (**Fig. 1A**). Cohort 1 leveraged our previously published longitudinal dataset [16], in which tumor kinetics were monitored at four timepoints (days 0, 22, 43, and 70), enabling temporal profiling across tumor initiation, progression, and late-stage disease. As expected, tumor numbers increased progressively over time in this cohort (**Fig. 1B**). Cohort 2 assessed how environmental perturbation shapes tumorigenesis using dietary modulation. Mice were fed either standard chow (CD; 3.3% crude fat) or a high-fat diet (HFD; 34.6% crude fat) for four weeks prior AOM-DSS treatment and remained on their respective diets until the experimental endpoint. Consistent with prior reports [17], [18], [19], [20], HFD exposure led to a 2-fold increase in tumor numbers compared with CD-fed controls (**Fig. 1B**). HFD-fed mice also exhibited increased body weight **(Fig. S1A-B**) and reduced colon length (**Fig. S1C**), confirming the metabolic and inflammatory impact of dietary intervention. Tumor size distribution was comparable between dietary groups, with approximately 40% of tumors exceeding 2 mm in diameter (**Fig. S1D**). Together, these complementary cohorts provided a robust experimental framework to dissect conserved and environment-modulated transcriptional programs shaping colorectal tumorigenesis.

**Figure 1.**
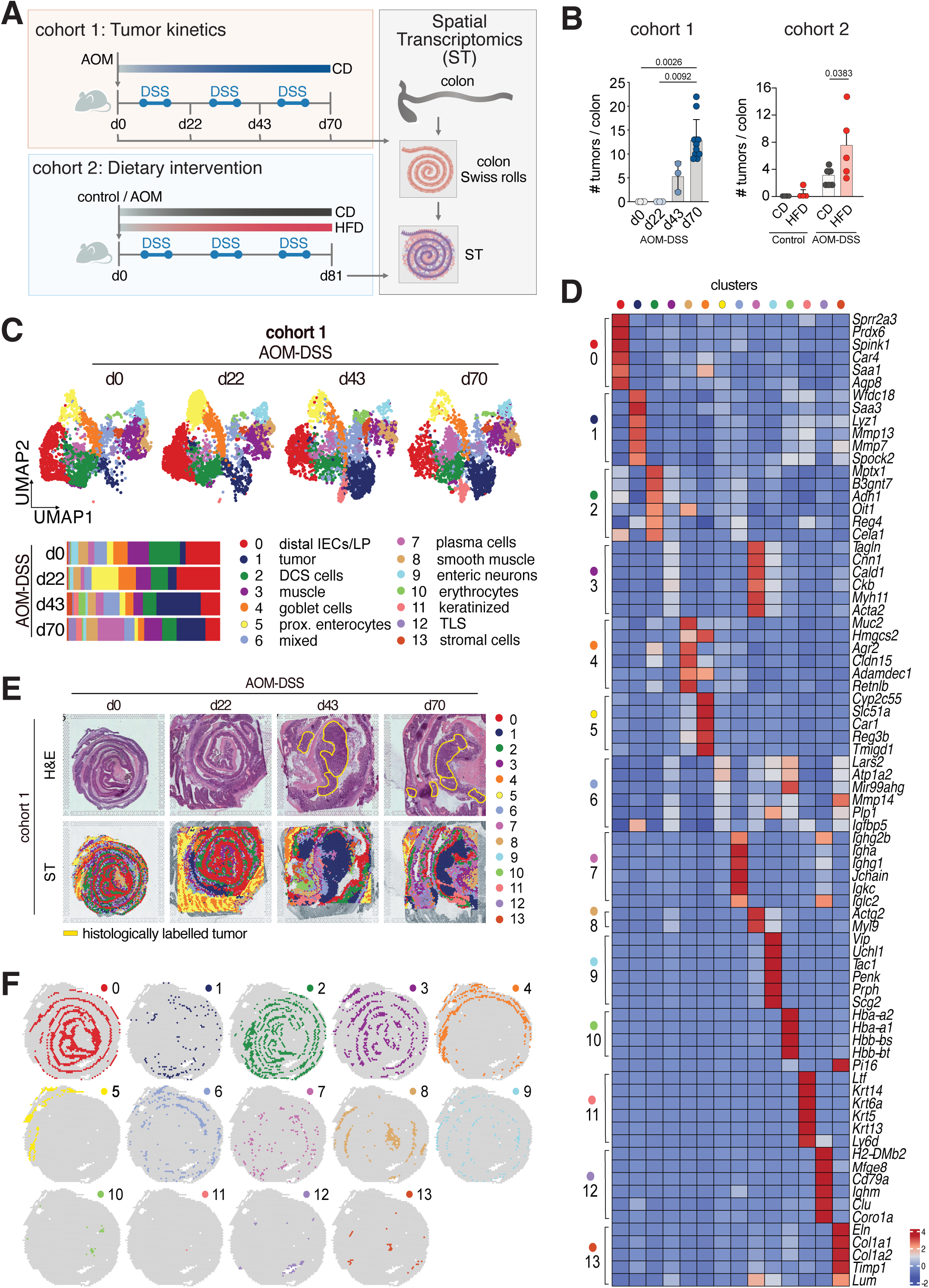
ST reveals a tumor-associated transcriptional program during AOM-DSS-induced colorectal tumorigenesis. **(A)** Experimental schematic of two complementary AOM-DSS mouse cohorts. Cohort 1: longitudinal sampling of colonic tumor kinetics at days (d) 0, 22, 43, and 70, following AOM administration and repeated DSS cycles. Cohort 2: dietary modulation, with mice maintained on standard chow diet (CD) or high-fat diet (HFD) following AOM-DSS treatment, or DSS only (control). Colon tissues were collected at indicated timepoints, processed as Swiss rolls, and subjected to Visium spatial transcriptomics (ST; 10x Genomics). **(B)** Quantification of tumor burden. Left: number of tumors per colon in cohort 1 across timepoints following AOM-DSS-induced tumorigenesis. Right: number of tumors per colon in cohort 2, with mice maintained on CD or HFD across controls and AOM-DSS-treated groups. Each dot represents one biological replicate. Data pooled from two or more (n=3-10 mice) individual experiments, shown as means ± SD. Unless specified, only p<0.05 are shown, determined by one-way ANOVA with Tukey’s multiple comparison when more than two groups. **(C)** Unsupervised clustering and annotation of ST spots from cohort 1. Top: Uniform Manifold Approximation and Projection (UMAP) using the Leiden algorithm resulted in 14 distinct clusters, color-coded by cluster. Bottom: cluster proportion analysis and relative abundance of each cluster across timepoints. **(D)** Heatmap of top 6 differentially expressed genes (DEGs) (shown genes p<0.001, |log2FC|>2) across spatial clusters. **(E)** Representative hematoxylin and eosin (H&E)-stained colon sections (top) and corresponding ST cluster maps (bottom) from cohort 1 at indicated timepoints. Histologically annotated tumor regions are outlined in yellow. **(F)** Spatial distribution of individual clusters (0-13) across colon tissue sections at d0. Data is representative of **(B)** two or more individual experiments with 3-10 mice per condition (each dot represent one biological replicate); **(C-F)** one mouse per timepoint from one experiment for spatial transcriptomics.

### ST identified a tumor-associated transcriptional program during AOM-DSS-induced colorectal tumorigenesis

To delineate spatially organized transcriptional programs underlying tumor development, we performed unbiased analysis of ST datasets from cohort 1. After quality-control filtering and removal of low-quality spots, non-coding RNAs, and mitochondrial genes, the dataset comprised 21,481 high-quality ST spots, with an average of 3,516 unique transcripts per spot. Unsupervised clustering using the Leiden algorithm identified 14 transcriptionally distinct clusters (**Fig. 1C-F**). Uniform Manifold Approximation and Projection (UMAP) and cluster proportion analysis across timepoints revealed progressive tissue remodeling, with increasing abundance of cluster 1 (**Fig. 1C**). Differentially expressed genes (DEG) classified cluster 1 as a tumor-associated cluster, characterized by the elevated expression of established tumor-linked markers, including *Spock2, Saa3, Mmp7*, and *Mmp13*, while normal epithelial programs such as goblet, absorptive, and proximal enterocyte markers were enriched in separate clusters, and smooth muscle, neuronal, stromal, and erythroid markers were restricted to non-epithelial compartments. (**Fig. 1D-F**). Histopathological evaluation of hematoxylin and eosin (H&E)-stained colon confirmed adenocarcinomas (e.g. clonal lesions with at least low-grade dysplasia) in cluster 1 enriched regions (**Fig. 1E**). Notably, cluster 1 was largely absent at baseline (day 0) and was detected at day 22, where it localized to discrete tissue regions prior to histological tumor detection, suggesting molecular detection of early tumor initiation (**Fig. 1E**). We interpret this cautiously as focal activation of a tumor-associated molecular program rather than definitive pre-histological detection. By day 43 and 70, cluster 1 was more abundant and showed spatial overlap with histologically defined tumor areas (**Fig. 1E, Fig. S1E**). The top 25 DEGs in cluster 1 were strongly enriched in this cluster and largely absent elsewhere, confirming the tumor-specific nature of this transcriptional program (**Fig. S1F**).

Cell type annotation of the remaining clusters was based on differential gene expression and spatial localization patterns, enabling assignment to epithelial, immune, stromal, and mesenchymal compartments (**Fig. 1C-F, Fig. S1E**). Detailed marker genes defining each cluster are provided in **Table S1**.

Overall, this analysis identified a tumor-enriched epithelial transcriptional program that was spatially and transcriptionally distinct from surrounding normal epithelial, immune, stromal, and muscle-associated compartments. These findings support the classification of cluster 1 as a transcriptionally unique neoplastic epithelial compartment and provide candidate genes for biomarker studies.

### ST of diet-perturbed colonic tumorigenesis revealed conserved tumor-associated signatures

To explore whether the tumor-associated program identified in cohort 1 was retained under environmental perturbation, we performed ST on healthy and tumorigenic colon tissues from mice exposed to either CD or HFD with and without AOM-DSS exposure, representing cohort 2. This cohort included one Visium section per condition and was therefore used to assess the consistency of spatial programs across controlled experimental contexts rather than to make animal-level statistical inferences. Upon filtering non-coding RNAs (ncRNAs) and mitochondrial protein coding genes, the dataset contained 24,520 individual spots, with an average of approximately 2,940 genes (nFeature_RNA) and 6,935 unique transcripts per spot (nCount_RNA). Quality-control metrics showed broadly comparable distributions across dietary and AOM-DSS conditions, with no evidence of systematic quality loss in any group (**Fig S2A-B**). UMAP visualization showed co-embedding of spots from the different experimental conditions, supporting integrated downstream clustering and comparative analysis (**Fig. S2C**). Histopathological assessment of colon sections confirmed the presence of tumors in AOM-DSS-treated mice, with the most prominent tumor burden observed in the HFD-fed cohort (**Fig. 2A, H&E**). Corresponding ST maps revealed discrete transcriptional domains, capturing both tumor and non-tumor compartments (**Fig. 2A, ST**). Clustering analysis across the entire cohort identified nine transcriptionally distinct clusters annotated by DEGs and spatial distribution (**Fig. 2A-B, Fig. S2D-E**).

**Figure 2.**
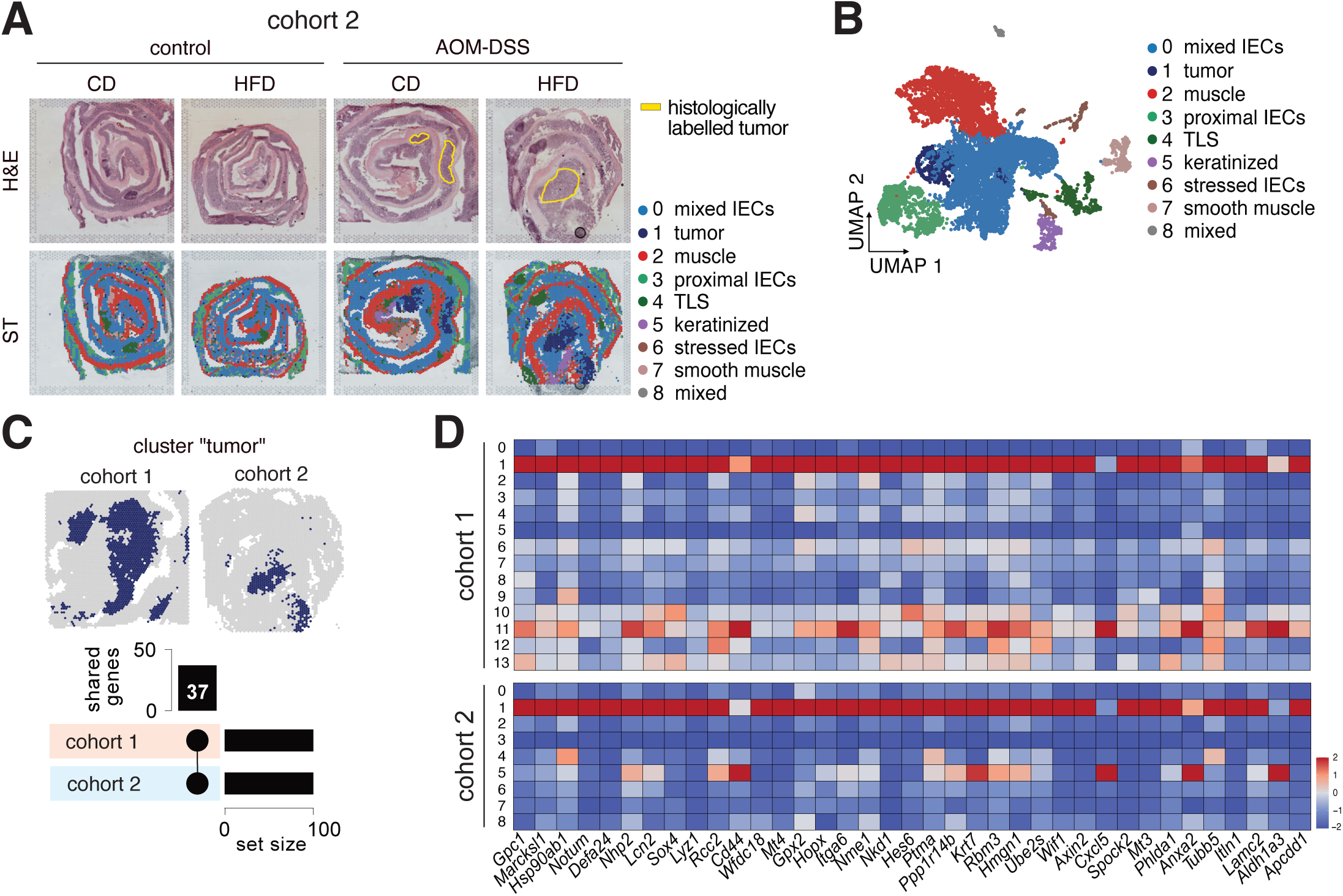
STof diet-perturbed colonic tumorigenesis reveals conserved tumor-associated signatures. **(A)** Top: representative H&E-stained colon Swiss-roll sections from mice maintained on CD or HFD, with or without AOM-DSS treatment. Bottom: corresponding ST cluster maps. Histologically defined tumor regions are outlined in yellow. **(B)** UMAP projection of spatial transcriptomic spots from cohort 2 using the Leiden algorithm resulted in 9 distinct clusters, color-coded by cluster and annotated by cell type. **(C)** Cross-cohort comparison of tumor-associated transcriptional programs. Top: spatial localization within colon Swiss-roll sections of the tumor cluster in cohort 1 and cohort 2. Bottom: intersection analysis of the top 100 DEGs defining the tumor cluster in each cohort, identifying 37 shared genes. **(D)** Heatmap showing expression level of 37 shared tumor-associated genes identified in (C) across clusters in cohort 1 and cohort 2. Data is representative of **(A-D)** one mouse per condition from one experiment for spatial transcriptomics.

A distinct tumor-associated transcriptional signature was found in cluster 1, characterized by elevated expression of canonical tumor markers including *Spock2, Wif1, Defa24, Mgp*, and *Mt4* (**Fig S2D).** In contrast, clusters enriched for normal epithelial programs, including mixed intestinal epithelial cells, proximal intestinal epithelial cells, and stressed or keratinized epithelial regions, showed distinct marker profiles (**Fig. S2D-E**). This separation of tumor-associated, normal epithelial, and mesenchymal programs helped distinguish malignant epithelial regions from healthy epithelial and non-epithelial tissue compartments. Spatial mapping confirmed that cluster 1 predominantly localized to histologically annotated tumor regions in both CD- and HFD-fed animals, defining it as the tumor niche **(Fig. 2A, Fig. S2E).** UMAP projection and cluster composition analysis confirmed that cluster 1 was present only in AOM-DSS-treated mice, with increased abundance in the HFD group, consistent with the increased tumor burden observed macroscopically (**Fig. S2F-G**). Analysis of the top 25 DEGs in cluster 1 showed cluster-specific transcriptional enrichment, with minimal expression across other clusters (**Fig. S2H**).

The remaining clusters were annotated using differential gene expression and spatial localization, identifying major epithelial, immune, stromal, and mesenchymal populations across the tissue (**Fig. 2A-B, Fig. S2D-E**). Cluster-specific marker genes are summarized in **Table S2**.

To assess the conservation of tumor-specific gene expression across independent cohorts, we compared the top 100 DEGs from tumor-associated clusters from cohort 1 and cohort 2, identifying 37 shared genes (**Figure 2C**). Heatmap analysis confirmed these genes were consistently enriched within the tumor-associated clusters and largely absent from other clusters (**Fig. 2D**). This transcriptional overlap supports the presence of a conserved tumor-specific gene program, independent of dietary background and cohort design. Although the spatial datasets have limited biological replication, the recurrence of this program across cohorts supports its potential utility for identifying tumor-associated regions in the colon.

### NNMF demonstrated tumor-specific and shared gene expression programs across cohorts

To complement cluster-based tissue annotation, we applied non-negative matrix factorization (NNMF) to the spatial gene-expression data to identify underlying transcriptional programs. NNMF decomposes the spot-by-gene expression matrix into latent factors defined by co-varying gene sets and spot-level factor activities [21]. Factors were prioritized based on consistent spatial localization across cohorts, top gene loadings, and concordance with histology or cluster-defined tissue compartments. Several factors captured expected anatomical programs: stF17 captured a muscle-specific contractile signature, including *Tagln, Acta2,* and *Myh11*, localizing to the muscularis layer, and stF19 reflected a tertiary lymphoid structures (TLS)-associated program, defined by *Cd74, Clu* and MHC-II components, localizing to lymphoid aggregate-rich regions (**Fig. S3A-C)**.

The factor stF13 was enriched in high tumor burden samples, but its top contributing genes revealed a keratinization- and stress-associated profile, including *Krt14*, *Krt13, Krt16, Lgals*, and multiple *S100* family members, characteristic for inflammatory, hyperproliferative, and wound-associated epithelial states rather than tumor-intrinsic transformation (**Fig. S3B-C**). Spatial mapping confirmed that stF13 localized predominantly to non-tumor regions (**Fig. S3A**).

Two factors (stF2 and stF7) emerged as tumor-associated gene programs, displaying strong spatial overlap with histologically annotated tumor regions in both cohorts (**Fig. 3A**). Under homeostatic conditions, stF2 exhibited broad activity throughout the tissue. In samples collected at later disease stages, its activity was more concentrated within tumor regions, suggesting a transcriptional program that is widespread during healthy conditions but reorganized and concentrated within the tumor niche during neoplastic transformation **(Fig. 3A**). The top-ranked genes of stF2, including *Igha* and *Igkc*, indicate the presence of IgA⁺ plasma cells within the tumor microenvironment **(Fig. 3B**). In parallel, the presence of *Agr2, Ceacam1, Dmbt1, Mlec,* and *Muc12a* among the top contributing genes suggests epithelial remodeling towards a secretory-like phenotype **(Fig. 3B**). Enrichment of *Hes1, Atf4, Hspa5*, and *Srsf2*, genes which are associated with the unfolded protein response and epithelial stress, further indicate an epithelial state adapted to inflammation and regenerative pressure **(Fig. 3B**). Altogether, stF2 likely reflects a mucosal immune niche characterized by plasma cell infiltration and secretory epithelial remodeling within the TME.

**Figure 3.**
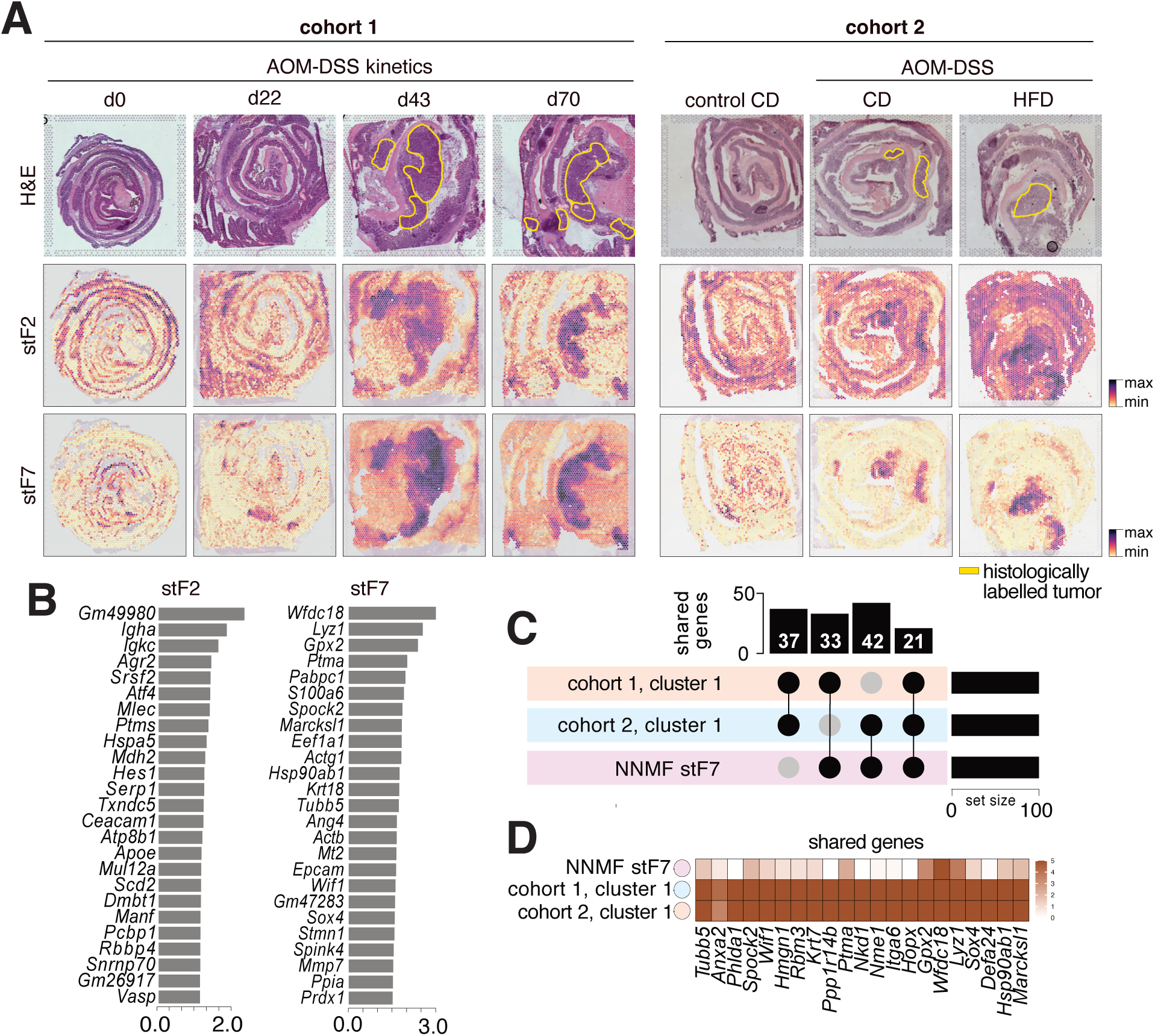
NNMF reveals tumor-specific and shared gene expression programs across cohorts. **(A)** Spatial mapping of NNMF-derived transcriptional programs across cohorts. Top: representative H&E-stained colon Swiss-roll sections from cohort 1 (longitudinal AOM-DSS model; d0, d22, d43, d70) and cohort 2 (CD and HFD with or without AOM-DSS). Histologically defined tumor regions are outlined in yellow. Bottom: spatial projection of NNMF-derived factors (stF2 and stF7), demonstrating strong enrichment within tumor regions across both cohorts. **(B)** Top-ranked genes contributing to NNMF-derived factors stF2 and stF7. **(C)** Intersection analysis of the tumor cluster-derived top 100 DEGs from cohort 1 and cohort 2, and the stF7 gene program. Overlap identifies 21 shared genes. **(D)** Heatmap showing expression level of 21 shared tumor-associated genes identified in (C) across tumor-associated clusters in cohort 1 and cohort 2, and the NNMF-derived tumor factor stF7. Data is representative of **(A-D)** one mouse per timepoint or condition from one experiment for spatial transcriptomics.

In contrast, stF7 showed low activity under homeostatic conditions but was strongly enriched in tumor-bearing tissues, exhibiting high spatial specificity to the tumor core with low activity in adjacent normal tissue **(Fig. 3A**). Its transcriptional profile characterized by proliferative (*Stmn1, Sox4, Eef1a1*), stress-responsive (*Lyz1, Spink4, Ang4*), and invasive neoplastic epithelial cells (*Spock2, Mmp7, Wif1*) **(Fig. 3B**). Notably, stF7 lacked prominent immune-associated markers, suggesting that it captures a tumor-intrinsic epithelial program associated with neoplastic transformation, proliferation, and tissue invasion.

NNMF also revealed transcriptional modules associated with disease state. For example, stF14 represents a plasma cell-associated program characterized by the gene expression of *Igha, Jchain, Igkc*, and *Iglc1* **(Fig. S3B**). Spatial mapping showed increased expression of stF14 over time; furthermore, stF14 was enriched in tumor-adjacent regions rather than within the tumor core, suggesting an increased plasma cell-associated transcriptional signal in the TME during tumor development **(Fig. S3A**).

The factor stF5 displayed higher activity in samples with greater tumor burden, particularly in HFD-fed AOM-DSS mice **(Fig. S3A**). This observation suggests a TME-specific adaptation exacerbated by diet. Spatial mapping revealed that stF5 was enriched in regions adjacent to tumor cores **(Fig. S3A**) The top contributing stf5 genes include markers linked to oxidative stress, lipid metabolism, and epithelial barrier changes (eg, *Fabp1, Gstm1, Prdx6, Cyp2b10*), potentially reflecting epithelial or immune cell populations responding to changes within the TME **(Fig. S3B**).

To identify a conserved tumor-enriched transcriptional program, irrespective of cohort design or environmental perturbation, we intersected the top 100 DEGs from tumor-associated cluster 1 in each spatial cohort with the gene set defining the tumor-associated NNMF factor stF7. This approach identified 21 shared genes (**Fig. 3C**). Heatmap visualization showed consistent enrichment of these genes across the tumor-associated clusters and stF7, with prominent contributors including *Wfdc18, Gpx2, Lyz1,* and *Ptma*, supporting their classification as a conserved tumor-specific transcriptional signature (**Fig. 3D**).

Altogether, gene-expression-based NNMF uncovered transcriptional programs that complemented cluster-based annotation. Factor stF2 reflected an immune-epithelial program with plasma cell infiltration and epithelial remodeling, whereas stF7 captured a tumor-intrinsic epithelial program enriched for proliferative, stress-responsive, and invasion-associated genes. The conservation of stF7 across both cohorts highlights its use as an additional tumor-enriched spatial program in experimental colitis-associated CRC.

### Single-cell transcriptomics resolved epithelial heterogeneity and defined a conserved tumor program

Although ST enabled comprehensive spatial mapping, Visium (10X Genomics) does not provide true single-cell resolution and captures mixed transcriptional signals from multiple cells within individual spots. To resolve cellular heterogeneity at a single-cell resolution, we performed scRNAseq on colonic cells isolated from AOM-DSS-treated mice under CD, low-fat diet (LFD), and HFD conditions, and DSS-only controls lacking tumors (**Fig. 4A**). Cells were sorted into immune (CD45⁺EpCAM⁻), epithelial (CD45⁻EpCAM⁺), and double-negative (DN; CD45⁻EpCAM⁻) fractions. A total of 84,970 high-quality cells were retained for downstream analysis. Unsupervised clustering identified 24 transcriptionally distinct clusters spanning epithelial, immune, and stromal compartments (**Fig. 4B, Fig. S4A**).

**Figure 4.**
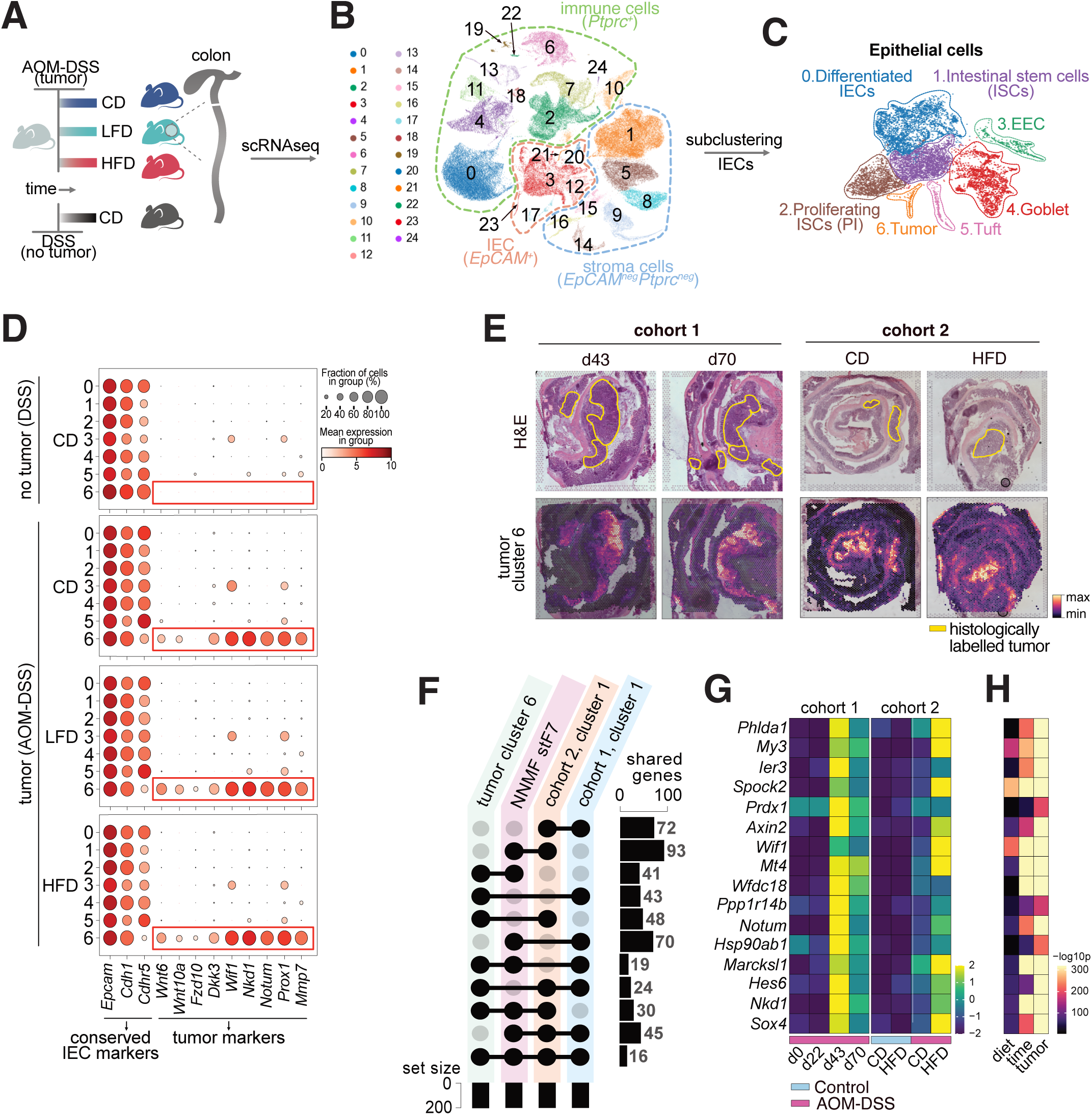
Single-cell transcriptomics identifies a conserved tumor epithelial program independent of diet and experimental cohort. **(A)** Schematic of experimental design for single-cell RNA sequencing (scRNAseq). Colon tissues were collected from mice subjected to AOM-DSS-induced tumorigenesis under different dietary conditions (chow diet [CD], low-fat diet [LFD], and high-fat diet [HFD]), as well as DSS-only controls. Tissue samples were collected and pooled from three mice per condition and processed for scRNAseq analysis. **(B)** Unsupervised clustering of scRNAseq data using the Leiden algorithm visualized as UMAP resulted in 24 distinct clusters, color-coded by cluster, and grouped into major cell populations: intestinal epithelial cells (IECs; *EpCAM*^+^), immune cells (*Ptprc*^+^), and stromal cells (EpCAM^neg^, *Ptprc^neg^*). **(C)** Unsupervised subclustering of IECs shown as UMAP projection, revealing 7 distinct epithelial sub populations annotated by cell type. **(D)** Dot plot showing expression of conserved epithelial and tumor-associated marker genes across epithelial clusters under different conditions (no tumor [DSS], and under AOM-DSS [CD, LFD, HFD]). Tumor-associated markers are selectively enriched in scRNAseq cluster 6 of tumor-bearing samples, while conserved epithelial markers are broadly expressed across conditions. **(E)** Spatial projection of scRNAseq-defined tumor-associated cluster 6 onto spatial transcriptomic sections. Top: representative H&E-stained colon sections from cohort 1 (at d43, d70) and cohort 2 (AOM-DSS; CD, HFD). Bottom: corresponding spatial enrichment of cluster 6, demonstrating stronger co-localization with histologically defined tumor regions (outlined in yellow). **(F)** Intersection analysis of the top 100 DEGs derived from ST tumor-associated cluster from cohort 1 and cohort 2, the stF7 gene program, and the scRNAseq derived tumor-associated cluster 6. Overlap identifies 16 shared genes. **(G)** Heatmap showing expression level of 16 shared tumor-associated genes identified in (F) across cohort 1 and cohort 2. **(I)** Heatmaps showing correlation of 16 shared tumor-associated genes identified in (F) and experimental variables, including diet, time and tumor burden. Data is representative of **(A-H)** three mice pooled per condition from one experiment for scRNAseq.

Within the immune compartment, 47,249 cells were grouped into 11 clusters annotated by differential gene expression and canonical lineage markers (**Table S3)**. The epithelial compartment comprised 9,075 cells of six lineages, and 28,646 stromal cells in seven clusters (annotated in **Table S3).** Comparative cluster-proportion analysis suggested diet-associated remodeling of immune and epithelial compartments, including increased B cells and reduced plasma cell proportions in HFD compared with CD and LFD conditions, as well as changes in keratinocyte and goblet cell frequencies (**Fig. S4B**).

To resolve epithelial heterogeneity and identify malignant epithelial populations, we isolated the IECs compartment and performed secondary clustering (**Fig. 4C**). Subclustering yielded seven transcriptionally distinct epithelial populations (**Fig. 4C, Fig. S4C**). Differentiated enterocytes (cluster 0) were defined by high expression of *Epcam, Fabp2, and Lgals3* and low expression of lineage-specific markers (**Fig. 4C, Fig. S4C-D**). Cluster 1 corresponded to intestinal stem cells (ISCs), marked by canonical stem cell genes, including *Ascl2, Lgr5,* and *Axin2* (**Fig. 4C, Fig. S4C-D**). A proliferative epithelial population (cluster 2) was identified by enrichment of cell-cycle genes such as *Mki67* and *Ube2c* (**Fig. 4C, Fig. S4C-D**). Secretory lineages comprised EECs (cluster 3, *Chga, Chgb*), goblet cells (cluster 4, *Agr2, Muc2*), and tuft cells (cluster 5, *Dclk1*) (**Fig. 4C, Fig. S4C-D**).

A distinct tumor-associated epithelial population (cluster 6) was identified exclusively in AOM-DSS-treated samples across the dietary conditions examined (**Fig. 4D, Fig. S4G**). While epithelial identity markers such as *Epcam* and *Cdh1* were broadly expressed across all epithelial clusters, tumor-associated genes were selectively enriched in cluster 6 and restricted to tumor-bearing conditions (**Fig. 4D**). In contrast, normal epithelial lineage markers defining differentiated enterocytes, goblet cells, enteroendocrine cells, tuft cells, and intestinal stem cells were enriched in separate epithelial clusters, supporting the distinction between the tumor-associated population and healthy epithelial states (**Fig. S4D)**. Cluster 6 displayed strong enrichment of tumor-linked and *Wnt*-associated genes, including *Wnt6*, *Wnt10a*, *Wif1*, *Nkd1*, *Prox1*, *Notum*, and *Mmp7* (**Fig. 4D**, **Fig. S4C-F**). Spatial projection of this transcriptional program onto colon sections showed enrichment within histologically defined tumor regions across both cohorts (**Fig. 4E**, **Fig. S4E**). Because projection from single-cell data to Visium spots is influenced by spot mixing and shared epithelial gene expression, we use this analysis to support the identity of the tumor-associated epithelial program rather than to replace histological tumor annotation.

Comparative integration of the scRNAseq tumor-associated epithelial cluster 6 with the spatial tumor clusters and the stF7 NNMF program identified a core set of 16 genes shared across datasets (**Fig. 4F**). These genes were consistently enriched in tumor-bearing samples in both spatial cohorts, increased with later disease stages in cohort 1, and were most evident in AOM-DSS-treated mice in cohort 2 (**Fig. 4G-H**). Their recurrence across spatial clustering, NNMF, and single-cell epithelial subclustering defines a conservative cross-modal tumor-associated signature. At the same time, the incomplete overlap among signatures emphasizes that individual approaches capture related but non-identical facets of malignant epithelial biology.

### Tumor-associated genes displayed conserved spatial specificity across mouse models and human CRC

To assess the translational relevance, we examined the expression of conserved murine tumor-associated genes across mouse and human colorectal tumors. Across murine cohorts, spatial mapping revealed distinct classes of candidate genes (**Fig. S5**). Notably, *Notum, Wif1, Nkd1, Mt3,* and *Mt4* showed limited expression in control or early-stage samples and preferential enrichment in tumor-core regions at later disease stages (**Fig. S5A**). By contrast, *Sox4, Spock2, Ier3, Wfdc18, Marcksl1, Phlda1*, and *Axin2* were similarly enriched in tumor-bearing samples but extended into surrounding regions, indicating association with tumor presence rather than tumor-restricted localization (**Fig. S5A**). Furthermore, *Prdx1, Hes6, Ppp1r14b,* and *Hsp90ab1,* displayed substantial basal expression throughout the colon with tumor-associated amplification, likely reflecting epithelial stress responses during tumor progression rather than tumor-specific induction (**Fig. S5A**). Thus, the murine candidate set encompasses both spatially concentrated tumor-associated markers and more broadly distributed epithelial programs.

To next assess whether this tumor-associated transcriptional program is conserved in human disease, we reanalyzed three published human colorectal adenocarcinoma specimen with annotated tumor and adjacent normal tissue regions using Visium HD [22] (**Fig. 5A).** The enhanced spatial resolution of Visium HD enables near single-cell resolution of transcripts within intact tissue architecture, thereby allowing precise discrimination between tumor-restricted and tumor-adjacent gene expression patterns. Using 8-µm spatial bins, we mapped candidate gene expression and quantified the relative distribution of gene-positive locations between the two tissue compartments (**Fig. 5A-C**).

**Figure 5.**
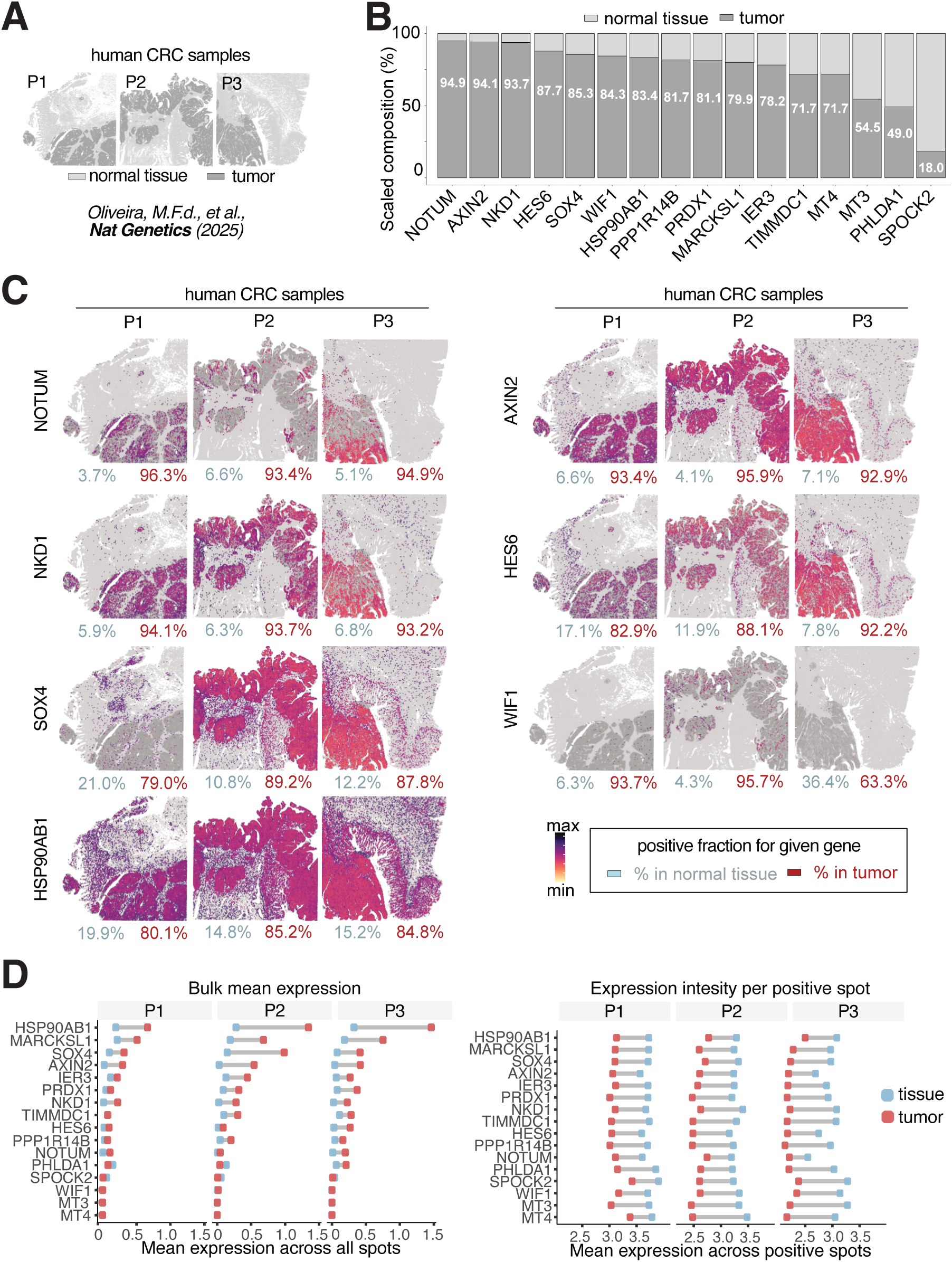
ST reveals conserved tumor-specific gene expression patterns in human CRC cohort **(A)** Representative Visium HD spatial transcriptomic maps from three human CRC specimens (P1-P3), showing tumor (dark grey) and adjacent normal tissue regions (light grey) [22]. **(B)** Quantification of spatial gene expression for candidate tumor-associated genes. Bar plots indicate the proportion of transcript signal localized to tumor (dark grey) versus normal tissue (light grey), averaged across the three CRC specimens (P1-P3). **(C)** Spatial expression maps of candidate tumor-associated genes across three CRC specimens. Gene expression of candidate tumor-associated genes is overlaid on tissue sections, with the proportion of transcript signal localized to tumor (red) versus normal tissue (light grey) for each individual specimen (P1-P3). **(D)** Left: bulk mean expression analysis showing mean gene expression of individual candidate genes in i) all tumor tissue spots (red) versus ii) all non-tumor tissue spots (blue). Right: Expression intensity analysis showing gene expression of individual candidate genes across i) tumor-positive (red) or ii) non-tumor-positive (blue) spots at single-cell resolution.

Across all three human CRC specimens, multiple candidate genes displayed pronounced enrichment within tumor areas compared with surrounding normal tissue (**Fig. 5A-C, Fig. S6A**). Notably, NOTUM, AXIN2, and NKD1 showed the strongest tumor-associated localization, accounting for 94.9%, 94.1%, and 93.7% of their detected transcripts confined to tumor tissue, respectively (**Fig. 5B).** This was consistent across the three individual specimens, as tumor-associated percentages ranged from 93.4% to 96.3% for NOTUM, 92.9% to 95.9% for AXIN2, and 93.2% to 94.1% for NKD1 **(Fig. 5C).** Furthermore, these markers exhibited up to 20-fold higher expression levels within tumor areas relative to other candidate genes (**Fig. S6B**), supporting their suitability as spatially confined tumor markers at near single-cell resolution.

A second group of genes, including HES6, SOX4, WIF1, HSP90AB1, PPP1R14B, and PRDX1 also demonstrated strong tumor enrichment, with more than 80% of spatial signal detected within tumor tissue across patients, supporting their classification as tumor-associated markers (**Fig. 5B-C)**. However, those transcripts were more variable among specimen, ranging from 63.3% to 95.7% preferential tumor specificity (**Fig. 5C**).

In contrast, others candidate genes, including MARCKSL1, IER3, TIMMDC1 (putative human analogue of *Wfdc18*), MT4, MT3, and PHLDA1 displayed broader spatial expression extending into adjacent non-tumor tissue, highlighting that not all tumor-associated genes are strictly tumor-specific and underscoring the importance of spatial analysis in distinguishing tumor-restricted from more broadly expressed markers. (**Fig. 5B, Fig. S6A**). Notably, bulk analysis comparing tumor and non-tumor regions showed that most candidate markers were enriched in tumors relative to surrounding tissue. However, when examined at the spatial-bin level, tumor cells expressing these markers exhibited lower mean expression levels than marker-positive spatial-bins located in non-tumor regions (**Fig. 5D**). This observation suggests that the apparent enrichment of these genes within tumor areas is driven primarily by an increased abundance of marker-positive cells rather than higher expression on a per-cell basis. Collectively, these analyses demonstrate partial conservation of the murine tumor-associated epithelial program in human CRC and highlight the importance of spatially resolved analyses to distinguish tumor-restricted markers from broader tumor-associated or reactive programs.

### A large-scale intestinal single-cell atlas resolved cellular diversity for spatial deconvolution

To enable accurate spatial deconvolution of ST data and resolve cellular composition at high resolution, we constructed a comprehensive intestinal single-cell reference atlas. We integrated seven publicly available [23], [24], [25], [26], [27], [28], [29] and in-house scRNAseq datasets encompassing healthy and tumor-bearing murine intestinal tissues. Following harmonized preprocessing and batch correction, the combined dataset comprised 622,529 high-quality intestinal cells spanning epithelial, immune, stromal, endothelial, neuronal, fibroblast, and smooth muscle compartments (**Fig. 6A**).

**Figure 6.**
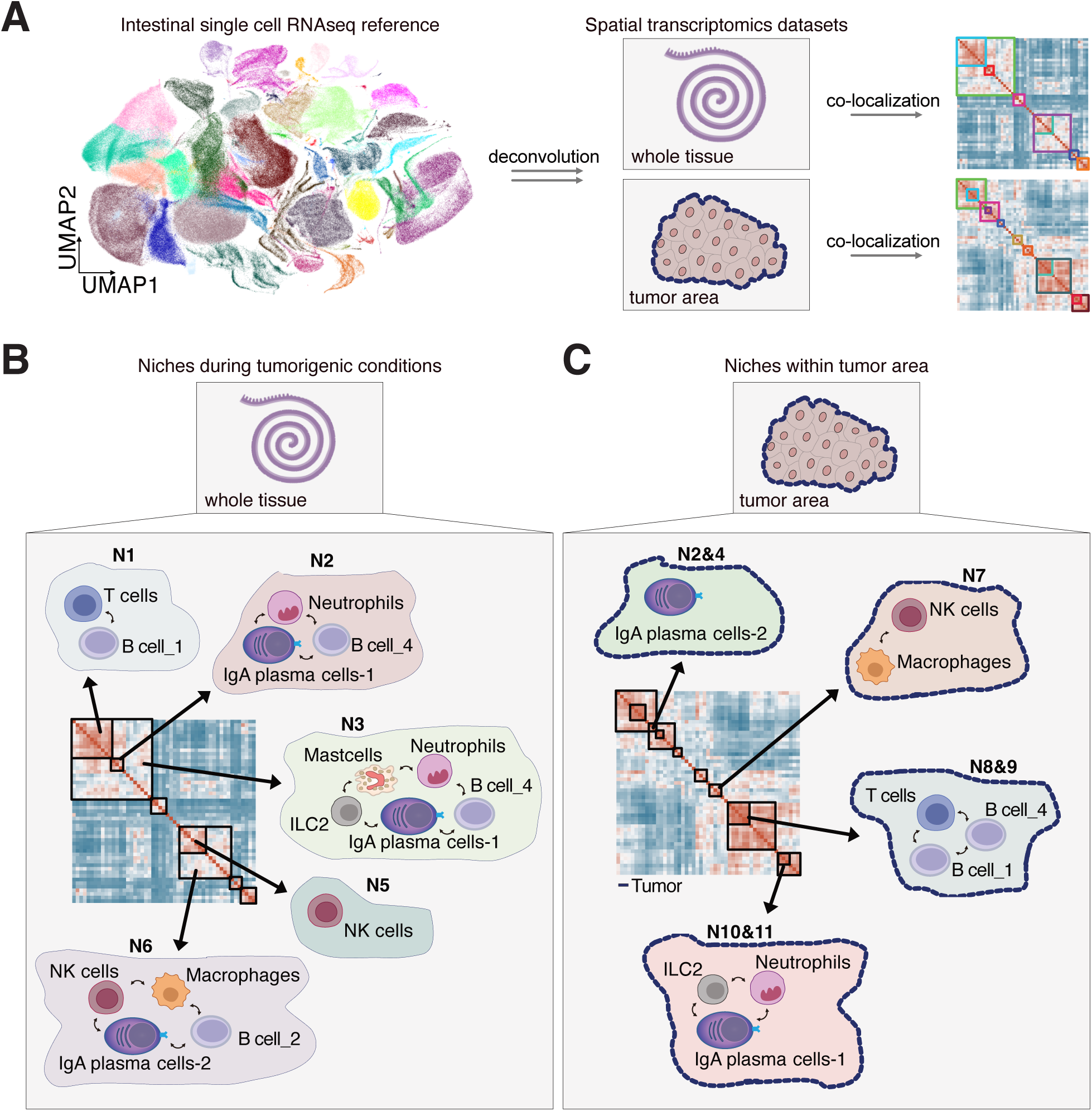
Spatial deconvolution reveals organized multicellular niches organization across whole tissue and tumor regions (**A)** Schematic of the analytical workflow. An integrated intestinal scRNAseq reference atlas was used for deconvolution of spatial transcriptomic datasets, followed by correlation-based co-localization analysis across i) whole tissue and ii) tumor-restricted regions, respectively. **(B)** Multicellular niches identified from whole-tissue co-localization analysis from tissues during tumorigenesis (cohort 1: AOM-DSS d43 and d70; cohort 2: CD and HFD of AOM-DSS treatment). Heatmap-derived clustering defines eight neighborhoods (N1-N8) based on pairwise correlations of inferred cell type abundances across all spatial transcriptomic spots. **(C)** Multicellular niches identified from tumor-restricted co-localization analysis. Only spatial spots classified as tumor were analyzed, yielding eleven neighborhoods (N1-N11) based on correlation of inferred cell type abundances.

Unsupervised clustering of the integrated dataset identified 51 transcriptionally distinct cell populations (**Fig. 6A, Fig. S7B-C**). DEG annotation of canonical marker gene expression enabled high-resolution identification of cell types and states across tissue compartments (**Fig. S7A**). Within the epithelial compartment, we distinguished enterocytes (*Fabp2, Fabp6*), intestinal stem cells (*Lgr5, Olfm4),* proliferating cells (*Mki67, Stmn1*), enteroendocrine cells (*Chga, Neurod1*), goblet cells (*Agr2, Muc2*), tuft cells (*Dclk1*), Paneth-like cells (*Lyz1, Defa22*), endothelial cells (*Cd34*), smooth muscle (*Acta2*), neuronal cells (*Uchl1*), keratinocytes (*Krt5, Krt14*), and stromal populations (*Vim, Pdgfra*) (**Fig. S7A-C**). The immune compartment was broadly represented and included T cells (*Cd3g*) with Th1 (*Tbx21*), Th2 (*Gata3, Il5*), Th17 (*Il17a*), and T regulatory (Treg) cell (*Foxp3*) subsets, as well as B cells (*Ms4a1, Cd19*), plasma cells (*Mzb1, Jchain*), and IgA⁺ plasma cells (*Igha*) (**Fig. S7A-C**). Myeloid populations comprised monocytes (*Cd14*), dendritic cells (*Itgax*), macrophages (*Fcgr1*), neutrophils (*S100a9*), and mast cells (*Cpa3*) (**Fig. S7A-C**). Together, this integrated atlas provided a comprehensive and well-annotated cellular reference for downstream spatial mapping of tumor-associated niches.

### Whole-tissue co-localization analysis identified multicellular niches during tumorigenesis

While gene-expression-based clustering identifies major transcriptional tissue domains, it may overlook less abundant cell populations contributing to the same spatial location. To better characterize the multicellular organization of the tissue, we used our integrated single-cell atlas (**Fig. 6A**) as a reference for spatial deconvolution to estimate cell-type abundances within individual Visium spots We then performed correlation-based cell-type co-occurrence analysis to identify associations between inferred cell-type abundances across spatial locations. This complementary approach provides a cell-type-resolved perspective on tissue organization, enabling the characterization of multicellular associations that may not be apparent from gene-expression clustering alone.

We applied this analysis to whole-tissue sections from cohort 1 and AOM-DSS-treated samples (CD and HFD) from cohort 2, without restricting the analysis to histologically defined tumor regions (**Fig. 6A-B, Fig. S8**). Hierarchical clustering of pairwise correlations between inferred cell-type abundances identified eight distinct groups of co-occurring cell populations (N1-N8), encompassing epithelial-dominant, structural, and immune-enriched tissue contexts (**Fig. S8A**). Several groups (i.e niches) showed distinct immune complexity. N5 was characterized by the co-occurrence of epithelial populations and NK cells, whereas N1 represented an adaptive immune-associated niche marked by co-occurrence of epithelial cells with B and T lymphocytes (**Fig. 6B, Fig. S8A**). More heterogeneous and immune-enriched hubs were observed in N3 and N6. N3 comprised multiple epithelial populations together with neutrophils, ILC2s, mast cells, B cells, and IgA⁺ plasma cells, whereas N6 formed an epithelial-centered hub enriched with B cells, IgA⁺ plasma cells, macrophages, and NK cells, suggesting coordinated variation in inferred immune and epithelial cell abundances (**Fig. 6B, Fig. S8A**). In contrast, N2 comprised a distinct immune-dominant niche characterized by strong co-occurrence of B cells, IgA⁺ plasma cells, and neutrophils and weaker association to proliferative epithelial populations (**Fig. 6B, Fig. S8A**). Together, whole-tissue cell-type co-occurrence analysis identified distinct patterns of association among epithelial and immune cell populations during tumorigenesis.

### Tumor-restricted co-localization analysis defined immune niches within the tumor microenvironment

To investigate cellular co-occurrence specifically within malignant regions, we repeated the correlation-based analysis using only spatial spots classified as tumor based on the combined molecular and histopathological annotation described above (cohort 1: d43 and d70; cohort 2: AOM-DSS CD and HFD) **(Fig. 1C-E**, **Fig. 2A-B**). This compartment-restricted analysis does not provide an independent tumor annotation, it rather asks which inferred cell populations co-occur within regions already assigned as tumor. Pairwise correlation of atlas-derived cell-type abundances within these tumor spots, followed by hierarchical clustering of the correlation matrix, identified eleven distinct multicellular niches (**N1-N11; Fig. 6C, Fig. S9A**).

Several niches were predominantly epithelial in composition. N1, N3, N4, and N5 were characterized by co-occurrence of multiple tumor epithelial states with minimal immune contribution, reflecting structured tumor-intrinsic epithelial compartments (**Fig. 6C, Fig. S9A**). In contrast, N11 showed associations among mesenchymal populations with limited correlations with immune cell types, potentially reflecting stromal-associated remodeling within tumor regions (**Fig. 6C, Fig. S9A**).

Other tumor-restricted niches displayed clear immune integration. N2 was defined by strong enrichment of IgA⁺ plasma cells co-localizing with multiple epithelial populations, suggesting structured tumor-plasma cell interaction zones (**Fig. 6C, Fig. S9A**). N7 represented a coordinated innate immune niche characterized by co-occurrence of NK cells and macrophages together with epithelial cells, thus indicating an organized innate immune presence within malignant tissue (**Fig. 6C, Fig. S9A**). N7 is also enriched within adaptive immune cells, such as multiple B cell populations co-localizing with T lymphocytes and epithelial cells, thus suggesting lymphoid-like assemblies embedded within tumor regions (**Fig. 6C, Fig. S9A**). Finally, N10 defined a pronounced inflammatory hub enriched for ILC2s, IgA⁺ plasma cells, and neutrophils co-occurring within tumor areas, thus highlighting structured immune presence within the TME (**Fig. 6C, Fig. S9A**). Collectively, the tumor-restricted co-localization analysis revealed that malignant regions are organized into both epithelial-dominant compartments and distinct immune-enriched hubs.

### Cell type-based NNMF revealed spatially organized intra-tumoral and TME immune programs

To further resolve the spatial organization of cellular niches, we performed NNMF on the atlas-derived cell-type abundance estimates. Unlike gene-expression-based NNMF, this approach identifies factors defined by combinations of inferred cell populations, providing a complementary, cell-type-resolved representation of spatial transcriptomic variation. Spatial projection of factor scores revealed distinct patterns associated with tumor-core, tumor-edge, and broader TME compartments across the analyzed sections **(Fig. 7A**).

**Figure 7.**
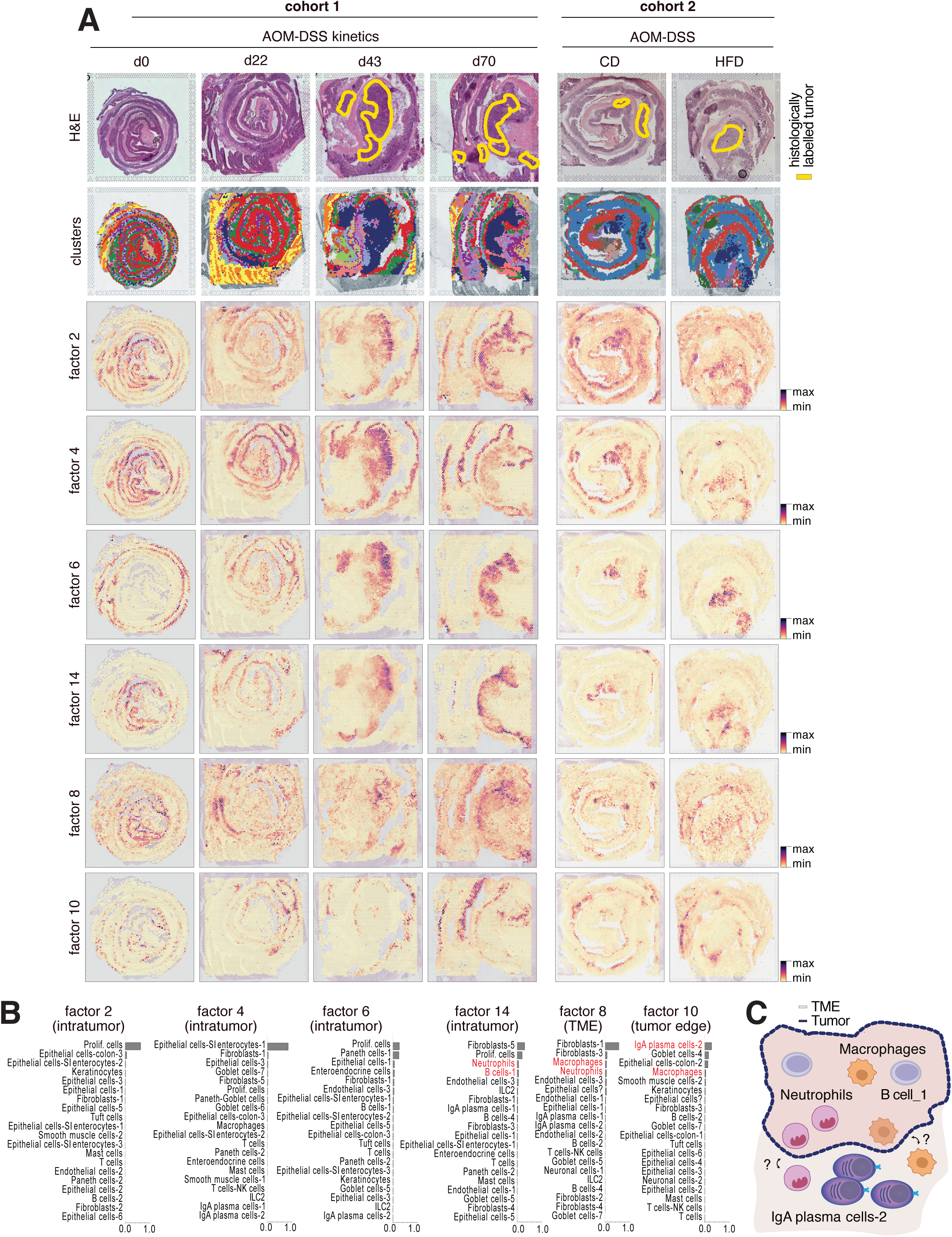
Spatial mapping of multicellular tumor niches reveals organized tumor-immune architecture **(A)** Top: representative H&E-stained colon sections from cohort 1 (d0, d22, d43, d70) and cohort 2 (CD and HFD following AOM-DSS treatment), with histologically defined tumor regions outlined in yellow. Second row: ST cluster maps. Bottom rows: spatial projection of selected NNMF-derived factors (factor 2, 4, 6, 14, 8, and 10), inferred by integration with the single-cell reference atlas (Fig. 6) across cohorts. **(B)** Top-ranked cell types contributing to each NNMF-derived factor. **(C)** Summarizing schematic representation of spatially organized tumor-immune niches identified by NNMF analysis. Tumor core outlined in dark blue. Data is representative of **(A-C)** one mouse per timepoint or condition from one experiment for spatial transcriptomics.

Factors 2, 4, 6, and 14 were enriched within tumor core regions across cohorts (**Fig. 7A**). Factors 2 and 4 were dominated by proliferative and differentiated epithelial populations, indicating tumor-intrinsic epithelial programs, whereas factor 6 included epithelial, fibroblast, and endothelial contributions, suggesting structured multicellular tumor-core regions (**Fig. 7B**). Factor 14 additionally showed contributions from neutrophils and B cells, suggesting an immune-associated component within tumor regions (**Fig. 7A-B**). In contrast, factor 8 preferentially localized to the broader TME extending beyond the tumor core (**Fig. 7A**), and was characterized by fibroblasts, macrophages, and neutrophils, suggesting stromal-myeloid enrichment surrounding malignant regions (**Fig. 7B**). Factor 10 localized preferentially near tumor borders and included contributions from IgA⁺ plasma cells, macrophages, and epithelial populations, potentially reflecting organized immune-epithelial interaction zones at the tumor edge (**Fig. 7A-B**). Together, these findings show that colorectal tumorigenesis is accompanied by a spatially organized immune architecture, defining distinct intratumoral and peritumoral immune hubs that may represent functionally specialized microenvironments within malignant tissue.

## Discussion

In the era of spatial biology, the identification of unbiased markers that reliably delineate tissue regions associated with distinct biological processes, anatomical structures, tumor compartments, and cellular niches has become essential. Beyond context-specific signatures, there is a growing need for conserved spatial biomarkers that robustly label defined tissue regions irrespective of temporal dynamics or external perturbations, such as dietary influences or inflammatory states. In this context, our analysis identified a set of genes that reproducibly demarcate tumor regions across conditions, remaining stable despite environmental modulation. These context-independent tumor markers provide a foundation for consistent spatial classification of tumor areas and represent a valuable resource for the field.

A central finding of this study was the identification of a tumor-associated epithelial program that is consistently detected across independent cohorts despite substantial differences in experimental design, disease progression and tumor burden. Notably, this program emerged early and became increasingly enriched within histologically define tumor regions during disease progression, indicating that ST can capture molecular hallmarks of transformation even prior to the formation of fully established histological changes. Its stability across diverse experimental settings indicates a core feature of neoplastic epithelial identity, rather than a context-dependent response. Integration with scRNAseq refined this signal to a discrete malignant epithelial population enriched for *Wnt*-associated and invasion-related genes, supporting its biologically conservation and functional relevance.

The translational relevance of this program is supported by its partial conservation in human disease. Reanalysis of human Visium HD colorectal cancer datasets [22] revealed that key markers, including NOTUM, NKD1, and AXIN2, were strongly restricted to tumor regions, whereas other markers displayed broader tumor-associated or tumor-adjacent expression patterns. This distinction highlights an important conceptual separation between genes that define tumor core identity and those reflecting epithelial stress, tissue remodeling, or reactive changes in the surrounding microenvironment.

Several computational frameworks have been developed to identify malignant cells and characterize tumor composition from transcriptomic data. Tools such as SpaCET [30], Cancer-Finder [31] and scMalignantFinder [32] are designed for malignant cell identification and tumor composition estimation. In contrast, our analysis was designed to identify tumor-associated epithelial programs conserved across experimental conditions and use their spatial localization to investigate the surrounding cellular environment. Rather than introducing a new malignancy classifier, our study combines gene-expression-based analyses with single-cell-informed deconvolution to explore the relationship between epithelial tumor programs and mucosal immune organization.

Beyond epithelial-intrinsic programs, our findings demonstrated that the tumor microenvironment is organized into recurrent, spatially defined multicellular niches. Whole-tissue co-localization analyses revealed epithelial-centered neighborhoods with varying degrees of immune integration, while tumor-restricted analyses resolved a more refined architecture intrinsic to malignant regions. These observations suggest that tumor progression is not merely accompanied by diffuse immune infiltration, but by the assembly of structured cellular communities that may actively shape tumor behavior.

A key strength of this study lies in the integration of a large-scale, single-cell intestinal reference atlas that enables robust spatial deconvolution. While conventional gene-expression clustering primarily identifies dominant transcriptional tissue domains, deconvolution-based analyses provide a complementary view of the inferred cellular composition within individual spatial locations. This enables the identification of recurrent multicellular co-occurrence patterns, including contributions from less abundant immune populations that may not independently define transcriptional clusters. To support this approach, we combined in-house and publicly available datasets [23], [24], [25], [26], [27], [28], [29] across healthy and tumor-bearing conditions, improving the representation of diverse and disease-associated cell states and addressing a common limitation in the spatial analyses of complex tissues. This comprehensive atlas permitted accurate reconstruction of epithelial, immune, stromal, and neuronal contributions across spatial contexts and facilitated the identification of spatially organized cell-cell interactions at near single-cell resolution.

Despite these advances, important limitations remain. Limited biological replication of the spatial datasets and the use of pooled samples for scRNAseq restrict the assessment of interindividual variability and generalizability. Furthermore, conventional Visium spots capture mixed cellular signals within each spot, while deconvolution accuracy depends on the representation of relevant cell states in the reference atlas. Consequently, inferred cellular co-occurrence does not establish direct physical or functional interactions, and the proposed immune niches require further validation using higher-resolution spatial approaches or functional experiments. Continued improvements in spatial resolution, multimodal integration, and disease-specific reference atlases will be essential to to overcome these limitations and better capture the complexity of tumor ecosystems. Within these constraints, our findings provide a spatially informed framework linking conserved epithelial tumor-associated programs to the organization of mucosal immune populations during inflammation-driven colorectal tumorigenesis.

## Material and methods

### Mice

All of the mice used in this study were on a C57BL/6 genetic background. Wild-type C57BL/6N mice were obtained from Taconic. Animals were used for experiments between 8 and 20 weeks of age. Mice were maintained on either a standard chow diet (CD; 9% kcal from fat, 3.3% crude fat), a low-fat diet (LFD; 10% kcal from fat, 4.1% crude fat), or a high-fat diet (HFD; 60% kcal from fat, 34.6% crude fat) (ssniff Spezialdiäten GmbH). The detailed composition of respective diets is provided in **Table S4**. Diets were provided ad libitum throughout the duration of the experiments. Sample sizes were determined based on pilot and preliminary studies. All animal experiments were conducted in accordance with national and institutional guidelines. Mice housed at Karolinska Institutet (Stockholm, Sweden) were maintained under specific pathogen-free conditions and handled according to protocols approved by the Stockholm Regional Ethics Committee.

### AOM-DSS model of colitis-associated CRC

Mice received a single intraperitoneal (i.p.) injection of AOM (Cat. No.: A5486, Sigma-Aldrich) at a dose of 10 mg/kg body weight. AOM was initially prepared at 10 mg/mL in water and further diluted to 1 mg/mL in PBS prior to injection. Dietary interventions (standard chow, LFD, or HFD) were initiated 4 weeks prior AOM administration and maintained throughout the experiment. One week following AOM injection, mice were administered 1.5–2% (w/v) DSS (molecular weight 40 kDa; (Cat. No.: DB001, TdB Consultancy) in the drinking water for 7 days, followed by a 14-day recovery period with regular drinking water. This DSS treatment cycle was repeated two additional times (three cycles in total), each separated by a 2-week recovery phase. Mice were euthanized at the indicated time points, and colons were collected for downstream analyses. Tumor number and size were assessed macroscopically using a digital caliper. Colon tissues were prepared as Swiss rolls for histological analysis. Hematoxylin and eosin (H&E)-stained sections were evaluated in a blinded manner, and tumors were classified based on differentiation status as mild atypia, atypia, pre-neoplastic, and neoplastic.

### Tissue processing and spatial transcriptomics of colon tissues (cohort 2)

Colon tissues from control mice (DSS-only) and AOM-DSS-treated mice maintained on either standard CD or HFD were collected at day 81 for spatial transcriptomic analysis. Immediately following euthanasia, colons were dissected, cleared of surrounding adipose tissue, and opened longitudinally. Luminal contents were removed by washing in cold PBS. Tissues were then prepared as Swiss rolls by rolling from distal to proximal with the luminal side facing inward, resulting in the distal colon positioned centrally and the proximal colon at the periphery. Swiss rolls were snap-frozen for 1 minute in cooled isopentane within a plastic tissue cassette. Frozen tissues were subsequently embedded in optimal cutting temperature (OCT) compound (Cat. No.: 4583, Sakura Tissue-Tek) on dry ice and stored at -80 °C. Cryosections (10 µm thickness) were generated using a pre-cooled cryostat and mounted onto oligo-barcoded capture areas (6.5 mm²) of Visium Spatial Gene Expression slides (10x Genomics). Sections were stored at -80 °C until further processing. Spatial transcriptomic library preparation was performed according to the manufacturer’s protocol (10x Genomics Visium) and as previously described [28]. H&E-stained images were acquired using a Leica DM5500 B microscope (Leica Microsystems) at 5× magnification. Whole-slide tile scans were generated and stitched using Leica Application Suite X (LAS X). cDNA synthesis and library preparation were performed following standard Visium protocols. cDNA was quantified using the ABI 7500 Fast Real-Time PCR System and analyzed with ABI 7500 v2.3 software. Sequencing libraries were generated according to the manufacturer’s instructions and sequenced on Illumina NovaSeq 6000 system by ESAI Genomics to a depth of approximately 200 million reads per sample, using the sequencing format of 28-10-10-90 (Read1-i7 index-i5 index-Read2).

### Tissue processing and library preparation for single-cell RNA sequencing

Colon tissues from three mice per condition of control (DSS-only) and AOM-DSS-treated mice maintained on standard CD, LFD, or HFD were collected at day 81 and processed for single-cell RNA sequencing. Cell isolation from intestinal tissue was adapted from a previously published protocol [33] with minor modifications. Briefly, colons were washed in cold PBS to remove luminal contents and mucus, opened longitudinally, and cut into ∼1 cm segments.

To isolate intestinal epithelial cells (IECs) and intraepithelial lymphocytes (IELs), tissue fragments were incubated for 30 min at 37 °C in HBSS supplemented with 5% FBS (Cat. No.: A5256701, Thermo Scientific), 5 mM EDTA (Cat. No.: 15575020, Thermo Scientific), 1 mM DTT (Cat. No.: D9779-5G, Sigma-Aldrich), and 15 mM HEPES (Cat. No.: 15630-080, Thermo Scientific), under gentle agitation. The resulting epithelium-enriched supernatant was filtered through a 100 µm cell strainer, washed in PBS containing 5% FBS and 1 mM EDTA, and cells were isolated using a 44-67% Percoll gradient (Cat. No.: GE17-0891-01, Sigma-Aldrich).

The remaining tissue was washed twice in PBS and enzymatically digested in serum-free HBSS (Cat. No.: 10041432, Thermo Scientific) containing Liberase TL (0.15 mg/mL, Cat. No.: 05 401 020 001, Roche) and DNase I (0.1 mg/mL, Cat. No.: 10104159001, Roche) at 37 °C with agitation (600 rpm) for 60 min. Following digestion, the suspension was filtered through a 100 µm strainer, washed, and lamina propria-enriched cells were isolated using a 44-67% Percoll gradient. Both epithelial and lamina propria fractions were collected from the Percoll interface, washed in HBSS, and processed for fluorescence-activated cell sorting (FACS).

Cells were incubated with Fc-blocking reagent (1:1000, Cat. No.: 14-0161-85, eBioscience) and stained with antibodies against TER-119 (Pacific Blue, Cat. No.: 13-5921-82, eBioscience), CD45.2 (PE/Cy7, Cat. No.: 109830, Biolegend), and EpCAM (FITC, Cat. No.: 118208, BioLegend) for 15 min at 4 °C. Full list of antibodies is provided in **Table S5**. DAPI was used for viability staining. Cell sorting was performed using a Sony SH800 cell sorter, and cells were collected into tubes containing complete RPMI medium (Cat. No.: R0883-500ML, Sigma-Aldrich) supplemented with 10% FBS, pooling cells from three mice per experimental group. Epithelial cells were isolated from the epithelium-enriched fraction by gating EpCAM⁺/CD45⁻ cells. From the lamina propria fraction, immune cells were sorted as EpCAM⁻/CD45⁺ and stromal cells as EpCAM⁻/CD45⁻ populations.

Approximately 16,000 cells per sample were loaded onto the Chromium Controller (10x Genomics) and processed using the Chromium Next GEM Single Cell 3′ v3.1 Dual Index kit with Feature Barcode technology for cell surface protein profiling. Library preparation was performed according to the manufacturer’s instructions.

Sequencing was carried out at the ESAI Genomics using Illumina NovaSeq 6000. Gene expression libraries were sequenced to a target depth of ∼300 million reads per sample, with read configuration 28-10-10-90 (Read1-i7 index-i5 index-Read2).

### Statistics

Quantitative data were analyzed using GraphPad Prism v8.0 software (GraphPad, USA). Comparisons were considered statistically significant when a p-value below 0.05 was reached.

### Data preprocessing and quality control of single-cell data

We performed quality control (QC) and filtering on single-cell RNA sequencing (scRNA-seq) data using the Scanpy (version 1.9.3) framework [34]. First, the single-cell RNA-seq outputs (i.e., raw sequencing files) were processed by Cell Ranger (version 6.1.2) provided by 10X Genomics to generate count matrices per sample.

Several filters were applied to the count data at the sample level as follows: For cell filtering, we used the following thresholds: >200 for the number of genes and <20% for mitochondrial gene percentage. In addition, the cells above 99th percentile based on number of genes by counts were filtered to remove the outliers. Doublet scores were calculated based on Scrublet (version 0.2.3) algorithm and cells with over doublet scores of 20 were removed [35]. For gene filtering, >3 criteria were used based on minimum number of expressed cells. Finally, all mitochondrial, Malat1 and Gm42418 were filtered.

### Analysis of spatial transcriptomics data

FASTQ files of raw sequences from spatial transcriptomics samples were processed using Space Ranger (version 1.3.1) from 10X genomics. Generated count matrices were processed based on the following filtering criteria: >300 for number of genes, >500 number of counts, >5 for filtering genes. Finally, the same filters were applied as single-cell data to filter the genes with low counts across all cells.

### Integration and clustering of single-cell transcriptomics samples

To create an integrated single cell object, we first concatenated the expression matrices and performed a selection of highly variable genes based on Pearson residual normalization [36]. For highly variable genes selection, we identified the 3000 highly variable genes per sample and then we selected the top 4,000 most-recurrent genes (5,000 for atlas). Subsequently, we performed dimensionality reduction on the collection of highly variable genes using principal component analysis (PCA) where 50 principal components were calculated. We then corrected for batch effects using Harmony by introducing the covariates such as study, technology, and sample [37]. We computed a neighborhood graph and the data was visualized with UMAP embedding method. We clustered cells using the Leiden algorithm with a resolution parameter ranging between 0.1 to 1.0 [38]. The optimal clustering was determined by calculating silhouette score for each 0.1 step change of resolution parameter. We then calculated the differentially expressed genes per cluster (one vs. rest) using Wilcoxon test for the identification of differentially expressed genes.

### Spatial cell type mapping

Finalized cell-type annotations were used as a reference for deconvolving Visium spatial transcriptomics data, enabling the inference of cell type–specific gene expression profiles based on their spatial distribution within tissue sections. Spatial deconvolution was performed using cell2location, a Bayesian modeling framework that integrates single-cell reference expression profiles with spatial transcriptomics data to estimate cell-type abundances per Visium spot [39]. Reference expression signatures were learned from annotated single-cell RNA-seq data using the cell2location regression model with batch correction enabled and cell-type annotations provided as categorical labels. The regression model was trained for 400 epochs using GPU acceleration. Posterior inference was performed using 1,000 posterior samples, with a batch size of 2,500 cells during sampling.

Spatial transcriptomics data were processed with experimental condition included as a batch covariate. Cell-type abundance inference was performed using the cell2location hierarchical Bayesian model by using the default setting for the expected number of cells per Visium spot and the RNA detection efficiency hyperparameter (detection_alpha) set to 20. The model was trained using full-batch variational inference, with all spatial locations included in training (train_size = 1), for 30,000 training epochs using GPU acceleration. Model convergence was assessed using the evidence lower bound (ELBO) loss trajectory.

### Cell-type co-occurrence analysis across experimental conditions

Cell-type co-occurrence analysis was performed using deconvolved cell-type abundance estimates for each Visium spot. For each sample, Pearson correlation coefficients were calculated between all pairs of cell types based on their spot-level proportions. Correlation matrices were generated per sample and compared between tumor-bearing and healthy mice to identify condition-specific differences in cell-type co-occurrence patterns. Groups of co-occurring cell populations (i.e., multicellular niches) were identified by hierarchical clustering of the correlation matrices. Each group represented cell types exhibiting correlated abundance patterns across spatial spots. The analysis was performed separately for whole-tissue sections and tumor-restricted regions. This compartment-specific strategy enabled detection of both broad tumorigenesis-associated niches and tumor-core or tumor-border niches that may be masked in whole-section analyses.

### Identification of transcriptional programs with factor analysis

Filtered and quality-controlled spatial transcriptomic samples were merged into a single dataset using an outer join on gene identifiers, retaining the full gene space across samples. For gene-expression-based NNMF, expression values were normalized to a fixed library size and log-transformed before applying non-negative matrix factorization (NNMF) using scikit-learn (version 1.5.0) [21]. Separately, cell-type-based NNMF was performed on spot-level cell-type abundance estimates obtained from cell2location deconvolution. NNMF was evaluated across a range of factor numbers (5–20), with root mean squared reconstruction error used to guide factor selection.

For both analyses, spot-level factor scores were mapped onto tissue sections for spatial visualization. Factor loadings were ranked to identify the most strongly contributing genes or cell types, respectively. To compare factor activities across experimental conditions, spot-level scores were aggregated by condition and scaled. Aggregated profiles were visualized using hierarchically clustered heatmaps to identify shared and condition-associated factor patterns.

### Analysis of public human CRC Visium HD data

Publicly available human colorectal cancer Visium HD data [22] were reanalyzed in this study. Three CRC sections (P1CRC [renamed P1], P2CRC [renamed P2], and P5CRC [renamed P3]) were included. The Space Ranger–processed 8-µm binned outputs were imported into R and analyzed using Seurat. For quality control, only on-tissue bins were retained. Bins classified as singlet or doublet certain were kept for downstream analysis, whereas reject and doublet uncertain bins were excluded. Tumor and non-tumor compartments were assigned on a per-sample basis according to the dominant published deconvolution label.

For gene expression analysis, filtered bins from each section were loaded as individual Seurat objects using the 8-µm binned matrices and log-normalized with the NormalizeData function. Normalized expression values were extracted at the bin level for selected human orthologs of the murine tumor-associated program. Spatial expression patterns were then mapped back to tissue coordinates together with the barcode-level compartment annotation. To quantify compartment-restricted expression, bins with normalized expression values greater than 0 were classified as gene-positive. For each gene and specimen, the proportions of gene-positive bins in tumor and non-tumor compartments were calculated separately. To account for differences in compartment size between sections, tumor and non-tumor proportions were further scaled to sum to 100% within each specimen before cross-sample summarization. Differences in normalized bin-level gene expression between tumor and non-tumor compartments were assessed using Wilcoxon rank-sum tests in R. Statistical analyses were performed independently for each sample.

## Supplemental material

**Fig. S1** provides supplementary characterization of the of both spatial transcriptomics cohorts 1 and 2, revealing a tumor-associated transcriptomic cluster in cohort 1. **Fig. S2** shows the general characterization of the spatial transcriptomic cohort 2, revealing a conserved tumor-associated molecular signature. **Fig. S3** shows supplementary information of the NNMF analysis, identifying spatially resolved transcriptional programs. **Fig. S4** provides supplemental information of the scRNAseq dataset, describing a tumor-associated epithelial program and cellular remodeling. **Fig. S5** shows the spatial distribution of candidate genes with distinct expression patterns. **Fig. S6** shows the spatial expression pattern of tumor-associated genes in human colorectal cancer, revealing tumor-specific and -unspecific molecular markers. **Fig. S7** provides supplemental information of the integrated single-cell atlas of the murine intestine. **Fig. S8** shows whole-tissue co-localization analysis revealing distinct niches during intestinal tumorigenesis. **Fig. S9** shows the tumor-restricted co-localization analysis revealing distinct niches within the TME. **Table S1** provides information of cell-specific cluster annotation of ST cohort 1. **Table S2** provides information of cell-specific cluster annotation of ST cohort 2. **Table S3** provides information of cell-specific cluster annotation of the scRNAseq dataset. **Table S4** provides composition details of individual diets used in this study. **Table S5** lists antibodies used in this study.

## Data availability

All data are available in the main text or the Supplementary Information file. Raw and processed data of the Visium v1 of AOM-DSS CRC under dietary intervention (cohort 2) and scRNAseq of AOM-DSS CRC under dietary intervention generated in this study have been deposited in The European Nucleotide Archive (ENA) repository (EMBL-EBI) with the accession code PRJEB64135. All other publicly available datasets used herein are available at GEO under accession codes GSE227598 [16], GSE169749 [28], GSE280318 [22], GSE124880 [29], GSE92332 [25], GSE123516 [23], GSE163638 [28], GSE190037 [27], SRP135960 [26], and SCP1038 [24].

## Acknowledgments

We thank all members of the Villablanca lab for helpful discussions; M. Lim for editorial assistance; R. Valentin for help in histological interpretation; the staff at the FENO facility (Karolinska Institutet) for tissue processing. E.J.V. was supported by grants from the Ruth and Richard Julin Foundation, the Swedish Research Council VR grant 2021-01277, and 2025-02977, Cancerfonden (22 2060 Pj and 25 4498 Pj) and Knut and Alice Wallenberg (KAW) foundation (KAW 2019.0315 and KAW 2024.0135), and the European Research Council (ERC) Synergy Grant 101118531.

A.S.R. is supported by the Heidelberg Faculty of Medicine at Heidelberg University through the Medical Data Scientist Fellowship. The authors acknowledge support from the National Genomics Infrastructure in Stockholm funded by Science for Life Laboratory, the Knut and Alice Wallenberg Foundation and the Swedish Research Council. The computation and data handling were enabled by resources provided by the Swedish National Infrastructure for Computing (SNIC) at UPPMAX partially funded by the Swedish Research Council through grant agreement no. 2018-05973. The authors have no additional financial interests.

## Author contributions

B.C.K., A.S.R., and E.J.V. conceived and designed the study. S.D., C.S. performed experiments and generated the data. B.C.K., A.S.R., N.H., and Y.C. curated and analyzed the data. N.G., C.C., and J.S-R. provided resources. B.C.K., A.S.R., and E.J.V wrote the original manuscript draft, and all authors contributed to reviewing and editing the manuscript. J.S.-R. supervised the computational work conducted by A.S.R. E.J.V. provided supervision and funding acquisition.

## Declaration of generative AI and AI-assisted technologies in the writing process

During the preparation of this work, the authors used ChatGPT 5.0 (OpenAI) to proofread selected paragraphs and improve readability through minor language editing during manuscript preparation. After using this tool/service, the authors reviewed and edited the content as needed and take full responsibility for the content of the publication.

## Supplementary Figure Legends

**Figure S1.** Spatial transcriptomic characterization reveals tumor-associated cluster. **(A)** Schematic representation of the longitudinal body weight change in percent normalized to the start of the experiment of mice from cohort 2 fed CD or HFD. Each dot represents the average body weight change from 6 individual animals per group pooled from two independent experiment, shown as means ± SD. **(B)** Schematic representation of the longitudinal body weight change in percent normalized to the start of the experiment of mice from cohort 2 fed CD or HFD following AOM-DSS treatment. Each dot represents the average body weight change from 6 individual animals per group pooled from two independent experiment, shown as means ± SD. **(C)** Colon length measurements at endpoint (day 81) from cohort 2. Each dot represents one mouse biological replicate. Data pooled from 2 or more (n=6 mice per group) individual experiments, shown as means ± SD. Unless specified, only p<0.05 are shown, determined by unpaired Student’s t test. **(D)** Distribution of tumor sizes across dietary groups in cohort 2. Tumors were categorized as <2 mm or ≥2 mm in diameter. **(E)** Spatial distribution of clusters (0-13) in colon tissue sections from cohort 1 at indicated timepoints (d22, d43, d70). **(F)** Heatmap of the top 25 DEGs in tumor cluster 1 compared with all other clusters. Data is representative of **(E, F)** one mouse per timepoint from one experiment for spatial transcriptomics.

**Figure S2.** Spatial transcriptomic characterization of cohort 2 uncovers conserved tumor-associated signature **(A, B)** Quality control metrics for the Visium spatial transcriptomics dataset across control and AOM-DSS-treated mice, maintained on CD or HFD. Violin plots show the number of detected genes per spot (nFeature_RNA) **(A)** and total transcript counts per spot (nCount_RNA) **(B).** Each point represents an individual spatial spot. **(C)** UMAP representation of the integrated spatial transcriptomic dataset, with spots colored by experimental condition. **(D)** Heatmap of top 6 DEGs per spatial clusters (0-8) identified in cohort 2. **(E)** Spatial projection of clusters (0-8) across colon tissue sections under control conditions (fed CD) and following AOM-DSS treatment (fed CD or HFD). **(F)** UMAP projection of cluster analysis of spatial transcriptomic spots from cohort 2 using the Leiden algorithm, stratified by condition (control and AOM-DSS; CD and HFD). **(G)** Cluster proportion analysis and relative abundance of each cluster stratified by condition (control and AOM-DSS; CD and HFD). **(H)** Heatmap of the top 25 DEGs in tumor-associated cluster 1 compared with all other clusters. Data is representative of **(A-H)** one mouse per condition from one experiment for spatial transcriptomics.

**Figure S3.** NNMF identifies spatially resolved transcriptional programs associated with tumor regions across cohorts **(A)** Spatial projection of NNMF-derived factors across cohorts. Top: representative H&E-stained colon sections from cohort 1 (d0, d22, d43, d70) and cohort 2 (CD and HFD following AOM-DSS treatment), with histologically defined tumor regions outlined in yellow. Bottom: spatial projection of selected NNMF-derived factors (stF17, stF19, stF13, stF14, stF5). **(B)** Top-ranked genes contributing to each NNMF-derived factor. **(C)** Heatmap showing activity of NNMF-derived factors across-samples from cohort 1 and cohort 2, stratified by condition (control vs AOM-DSS and cohort 1: day 0, 22, 43, 70, and cohort 2: CD vs HFD). Data is representative of **(A-C)** one mouse per timepoint or condition from one experiment for spatial transcriptomics.

**Figure S4.** Single-cell transcriptomics uncovers tumor-associated epithelial programs and cellular remodeling **(A)** Dot plot showing expression of top DEGs across clusters (0-23) with annotation of cell populations. **(B)** Relative proportions and compositional changes of major cellular compartments (epithelial, stromal, and immune cells) across dietary and treatment conditions (CD, LFD, and HFD following AOM-DSS treatment). **(C)** Dot plot of top DEGs across epithelial subclusters. **(D)** UMAP projection of epithelial subclusters overlaid with expression level of canonical marker genes used for cell type cluster annotation. **(E)** Spatial projection of annotated epithelial subcluster signatures onto tissue sections under CD and HFD conditions following AOM-SS treatment. **(F)** UMAP feature plots of selected tumor-associated genes, showing their enrichment within the tumor annotated cluster. **(G)** Relative abundance of epithelial subclusters across conditions. Data is representative of **(A-G)** three mice pooled per condition from one experiment for scRNAseq.

**Figure S5.** Spatial distribution of candidate genes with distinct expression patterns across murine colorectal tumorigenesis **(A)** Spatial expression maps of candidate tumor-associated genes across cohort 1 (d0, d22, d43, d70 following AOM-DSS) and cohort 2 (CD and HFD following AOM-DSS). Top: representative H&E-stained colon sections with histologically defined tumor regions outlined in yellow. Bottom: spatial expression pattern of individual genes. Genes are grouped based on spatial expression patterns: tumor core-restricted, tumor presence-associated, and tumor-unspecific. Data is representative of one mouse per timepoint or condition from one experiment for spatial transcriptomics.

**Figure S6.** Spatial expression patterns of tumor-associated genes in human colorectal cancer reveals tumor-specific and -unspecific molecular markers. **(A)** Spatial expression maps of selected tumor-associated genes across three human CRC specimens (P1-P3). Gene expression is overlaid on tissue sections, with corresponding quantification of transcript localization to tumor (red) versus normal tissue (blue) per specimen. **(B)** Quantification of expression level of each candidate gene per CRC specimens (P1-P3).

**Figure S7.** Integrated single-cell atlas of the murine intestine as large-scale reference. **(A)** Dot plot showing expression of top DEGs across clusters (0-50). **(B)** Left: UMAP projection of single cell clustering analysis using the Leiden algorithm resulted in 51 distinct clusters, color-coded by cluster. Right: cluster annotation based on top DEGs from (A). **(C)** UMAP projection overlaid with expression level of canonical marker genes used for cell type cluster annotation.

**Figure S8.** Whole-tissue co-localization analysis identifying distinct niches during intestinal tumorigenesis. **(A)** Correlation heatmap of inferred cell type abundances across all spatial transcriptomic spots from AOM-DSS treated samples (cohort 1: d43, d70; cohort 2: CD and HFD). Hierarchical clustering of pairwise correlations defines eight neighborhoods (N1-N8).

**Figure S9.** Tumor-restricted co-localization analysis of spatial transcriptomic data reveals distinct cellular niches within the TME. **(A)** Correlation heatmap of inferred cell type abundances restricted to tumor-classified spatial transcriptomic spots from cohort 1 (d43, d70) and cohort 2 (AOM-DSS CD and HFD). Hierarchical clustering defines eleven neighborhoods (N1-N11).

