## Supplementary figures and images for "Spatial mapping of colorectal cancer reveals conserved epithelial programs and immune niche architecture"

### Supplementary Figures

#### Fig. S1

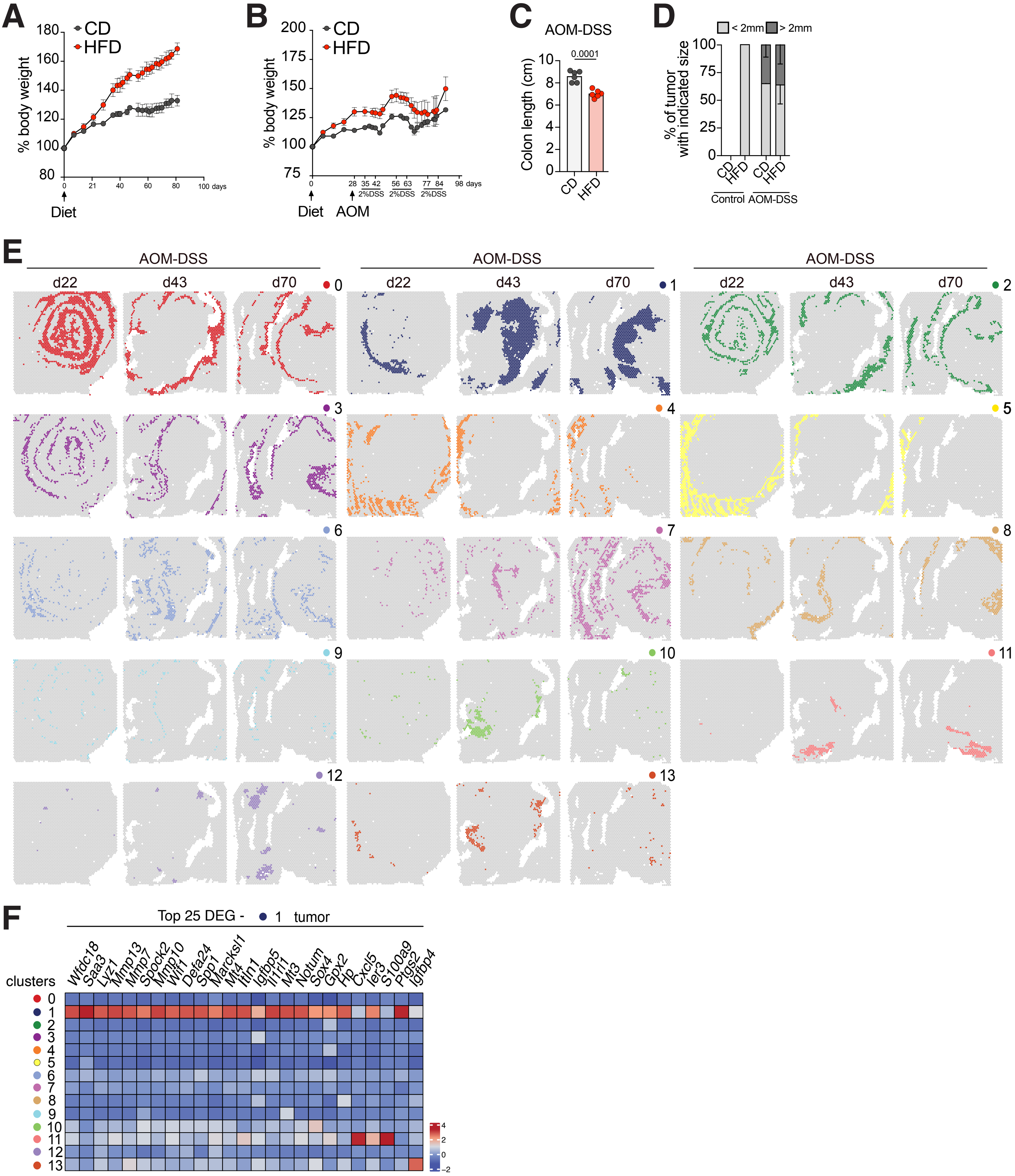


A
CD
HFD
% body weight
180
160
140
120
100
80
0 21 40 60 80 100 days
Diet
B
CD
HFD
% body weight
200
175
150
125
100
75
0 28 35 42 56 63 77 84 98 days
2%DSS 2%DSS 2%DSS
Diet AOM
C
AOM-DSS
0.0001
Colon length (cm)
10
8
6
4
2
0
CD
HFD
D
< 2mm
> 2mm
% of tumor with indicated size
100
75
50
25
0
CD HFD CD HFD
Control AOM-DSS
E
AOM-DSS AOM-DSS AOM-DSS
d22 d43 d70 0
d22 d43 d70 1
d22 d43 d70 2
3
4
5
6
7
8
9
10
11
12
13
F
Top 25 DEG - 1 tumor
clusters
Wfdc18
Saa3
Lyz1
Mmp13
Mmp7
Spock2
Mmp10
Wif1
Defa24
Spp1
Marcksl1
Mt4
Itln1
Igfbp5
Il1rl1
Mt3
Notum
Sox4
Gpx2
Hp
Cxcl5
Ier3
S100a9
Ptgs2
Igfbp4
0
1
2
3
4
5
6
7
8
9
10
11
12
13
4
2
0
−2

#### Fig. S2

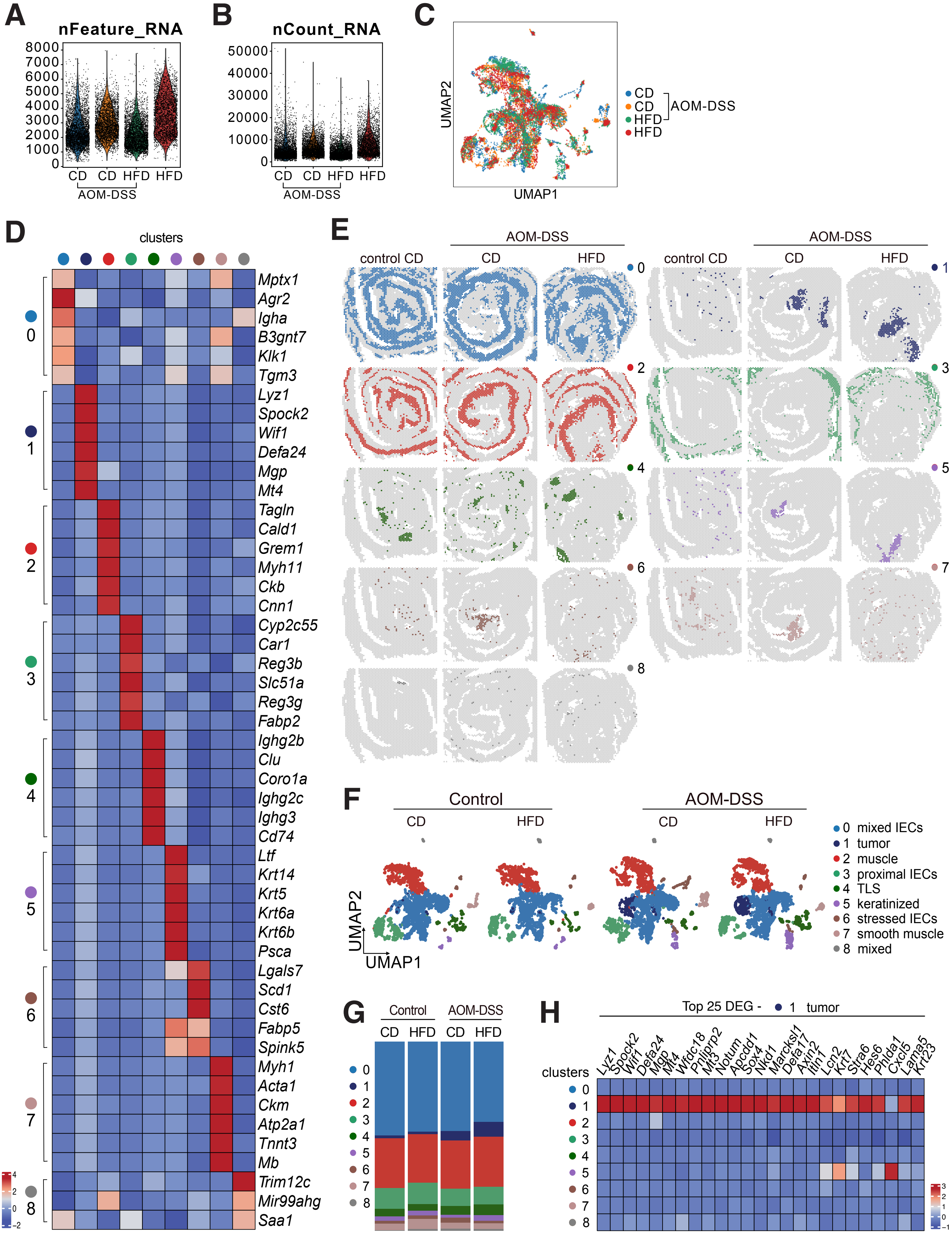


A
nFeature_RNA
8000
7000
6000
5000
4000
3000
2000
1000
0
CD
CD
HFD
HFD
AOM-DSS
B
nCount_RNA
50000
40000
30000
20000
10000
0
CD
CD
HFD
HFD
AOM-DSS
C
UMAP2
UMAP1
CD
CD
HFD
HFD
AOM-DSS
D
clusters
0
Mptx1
Agr2
Igha
B3gnt7
Klk1
Tgm3
1
Lyz1
Spock2
Wif1
Defa24
Mgp
Mt4
2
Tagln
Cald1
Grem1
Myh11
Ckb
Cnn1
3
Cyp2c55
Car1
Reg3b
Slc51a
Reg3g
Fabp2
4
Ighg2b
Clu
Coro1a
Ighg2c
Ighg3
Cd74
5
Ltf
Krt14
Krt5
Krt6a
Krt6b
Psca
6
Lgals7
Scd1
Cst6
Fabp5
Spink5
7
Myh1
Acta1
Ckm
Atp2a1
Tnnt3
Mb
8
Trim12c
Mir99ahg
Saa1
4
2
0
−2
E
AOM-DSS
control CD
CD
HFD
AOM-DSS
control CD
CD
HFD
0
1
2
3
4
5
6
7
8
F
Control
CD
HFD
AOM-DSS
CD
HFD
UMAP2
UMAP1
0 mixed IECs
1 tumor
2 muscle
3 proximal IECs
4 TLS
5 keratinized
6 stressed IECs
7 smooth muscle
8 mixed
G
Control
AOM-DSS
CD
HFD
CD
HFD
0
1
2
3
4
5
6
7
8
H
Top 25 DEG - 1 tumor
clusters
Lyz1
Spock2
Wif1
Defa24
Mgp
Mt4
Wfdc18
Pnliprp2
Mt3
Notum
Apcdd1
Sox4
Nkd1
Marcksl1
Defa17
Axin2
Itln1
Lcn2
Krt7
Stra6
Hes6
Phlda1
Cxcl5
Lama5
Krt23
0
1
2
3
4
5
6
7
8
3
2
1
0
−1

#### Fig. S4

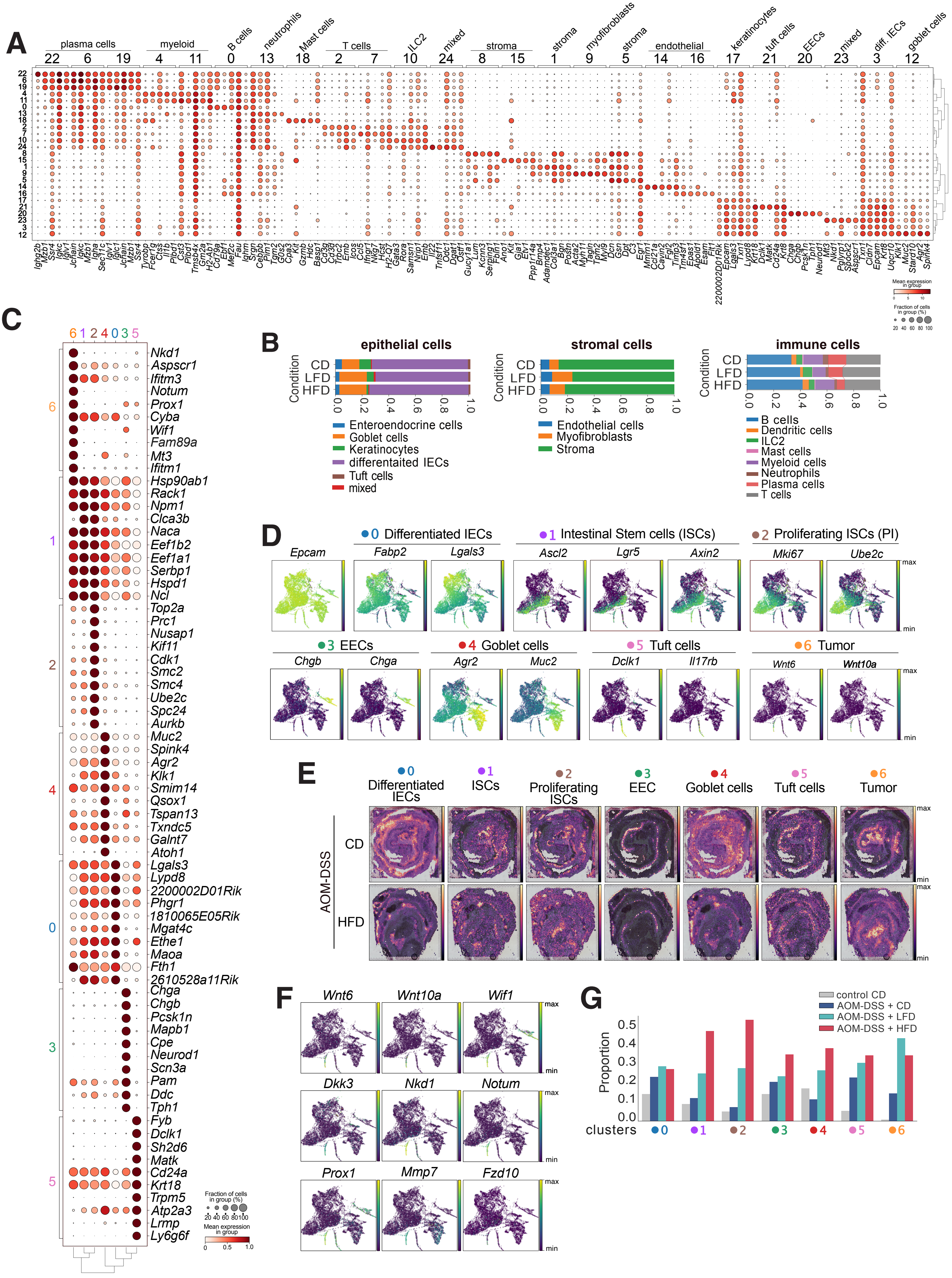

A
plasma cells
myeloid
B cells
neutrophils
Mast cells
T cells
ILC2
mixed
stroma
stroma
myofibroblasts
stroma
endothelial
keratinocytes
tuft cells
EECs
mixed
diff. IECs
goblet cells
22 6 19 4 11 0 13 18 2 7 10 24 8 15 1 9 5 14 16 17 21 20 23 3 12
22
6
19
4
11
0
13
18
2
7
10
24
8
15
1
9
5
14
16
17
21
20
23
3
12
Ighg2b Mzb1 Ssr4 Igkc Iglv1 Jchain Igkc Mzb1 Igha Sec11c Iglv1 Iglc1 Jchain Mzb1 Ssr4
Tyrobp Fcer1g Ctss Il1b Plbd1 Cst3 Plbd1 Tmsb4x Gm2a H2-Ab1
Cd79a Ebf1 Mef2c Fau Ighm Srgn Cebpb Pim1 Tgm2 G0s2
Cpa3 Kit Gzmb Hdc Basp1 Cd3g Cd3d Trbc2 Emb Icos Ccl5 Ifngr1 Nkg7 Hcst H2-Q7
Gata3 Rora Samsn1 Nrip1 Emb Il22 Tnfsf11 Odc1 Dgat1 Ostf1
Gucy1a1 Lum Kcnn3 Serping1 Fbln1 Ano1 Kit Gja1 Etv1 Ppp1r14a
Bmp4 Adamdec1 Col3a1 Bgn Postn Acta2 Myh11 Tagln Tpm2 Myl9 Dcn Gsn Dpt C3 Egr1
Mmrn1 Ccl21a Cavin2 Fgl2 Timp3 Tm4sf1 Epas1 Apold1 Esam Flt1
2200002D01Rik Epcam Lgals3 Txn1 Lypd8 Krt18 Dclk1 Matk Cd24a Krt8
Chga Chgb Pcsk1n Tph1 Neurod1 Mt3 Nkd1 Pglyrp1 Spock2 Aspscr1
Txn1 Cldn7 Epcam Krt8 Uqcr10 Klk1 Muc2 Stard10 Agr2 Spink4
Mean expression in group
0 5 10
Fraction of cells in group (%)
20 40 60 80 100
B
epithelial cells
Condition
CD
LFD
HFD
0.0 0.2 0.4 0.6 0.8 1.0
Enteroendocrine cells
Goblet cells
Keratinocytes
differentaited IECs
Tuft cells
mixed
stromal cells
Condition
CD
LFD
HFD
0.0 0.2 0.4 0.6 0.8 1.0
Endothelial cells
Myofibroblasts
Stroma
immune cells
Condition
CD
LFD
HFD
0.0 0.2 0.4 0.6 0.8 1.0
B cells
Dendritic cells
ILC2
Mast cells
Myeloid cells
Neutrophils
Plasma cells
T cells
C
6 1 2 4 0 3 5
6
Nkd1
Aspscr1
Ifitm3
Notum
Prox1
Cyba
Wif1
Fam89a
Mt3
Ifitm1
1
Hsp90ab1
Rack1
Npm1
Clca3b
Naca
Eef1b2
Eef1a1
Serbp1
Hspd1
Ncl
2
Top2a
Prc1
Nusap1
Kif11
Cdk1
Smc2
Smc4
Ube2c
Spc24
Aurkb
4
Muc2
Spink4
Agr2
Klk1
Smim14
Qsox1
Tspan13
Txndc5
Galnt7
Atoh1
0
Lgals3
Lypd8
2200002D01Rik
Phgr1
1810065E05Rik
Mgat4c
Ethe1
Maoa
Fth1
2610528a11Rik
3
Chga
Chgb
Pcsk1n
Mapb1
Cpe
Neurod1
Scn3a
Pam
Ddc
Tph1
5
Fyb
Dclk1
Sh2d6
Matk
Cd24a
Krt18
Trpm5
Atp2a3
Lrmp
Ly6g6f
Fraction of cells in group (%)
20 40 60 80 100
Mean expression in group
0 0.5 1.0
D
Epcam
0 Differentiated IECs
Fabp2
Lgals3
1 Intestinal Stem cells (ISCs)
Ascl2
Lgr5
Axin2
2 Proliferating ISCs (PI)
Mki67
Ube2c
max
min
3 EECs
Chgb
Chga
4 Goblet cells
Agr2
Muc2
5 Tuft cells
Dclk1
Il17rb
6 Tumor
Wnt6
Wnt10a
max
min
E
0 Differentiated IECs
1 ISCs
2 Proliferating ISCs
3 EEC
4 Goblet cells
5 Tuft cells
6 Tumor
AOM-DSS
CD
max
min
HFD
max
min
F
Wnt6
Wnt10a
Wif1
max
min
Dkk3
Nkd1
Notum
max
min
Prox1
Mmp7
Fzd10
max
min
G
control CD
AOM-DSS + CD
AOM-DSS + LFD
AOM-DSS + HFD
Proportion
0.5
0.4
0.3
0.2
0.1
0.0
clusters
0 1 2 3 4 5 6

#### Fig. S5

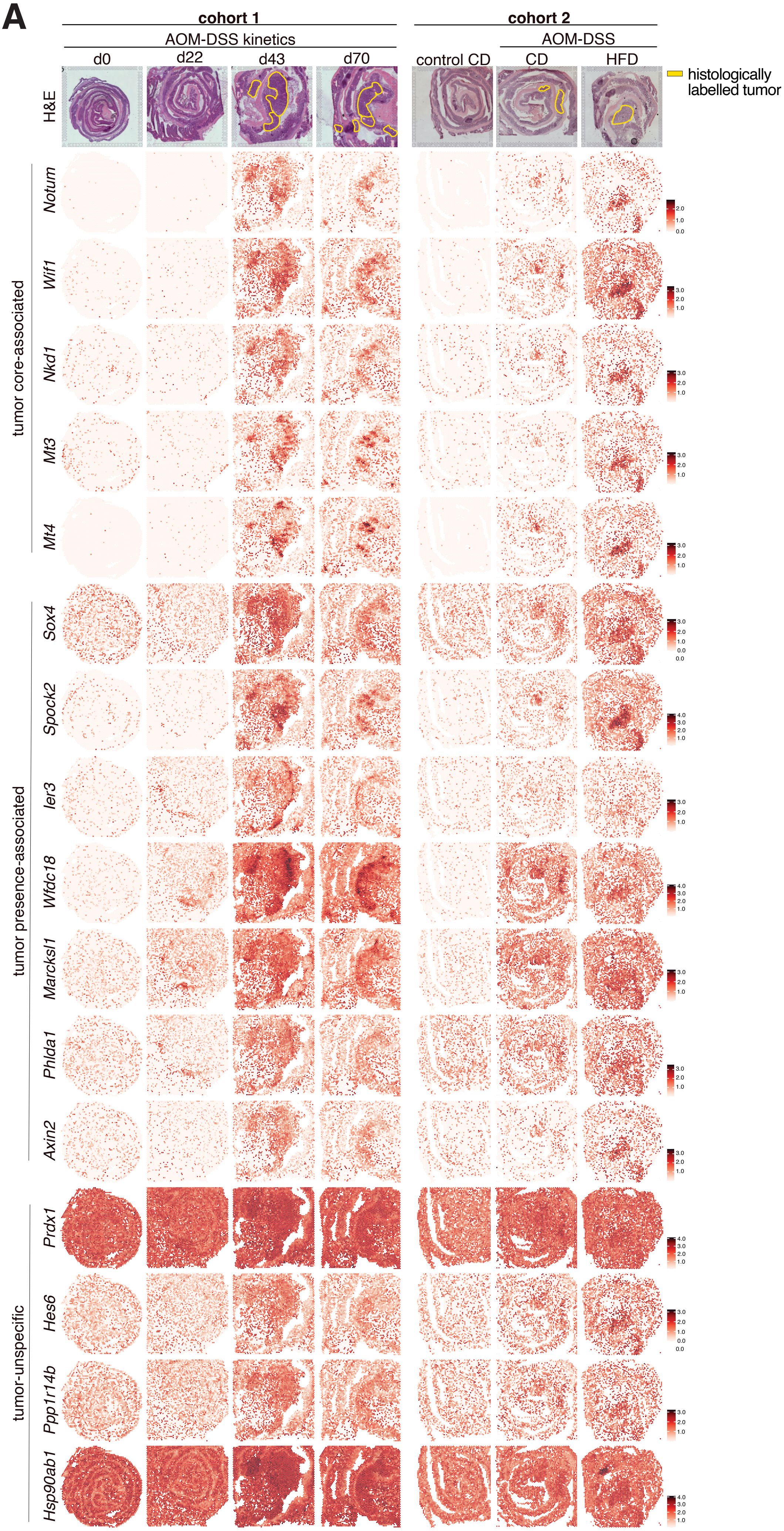

A
cohort 1
AOM-DSS kinetics
d0
d22
d43
d70
cohort 2
control CD
AOM-DSS
CD
HFD
H&E
histologically labelled tumor
tumor core-associated
Notum
2.0 1.0 0.0
Wif1
3.0 2.0 1.0
Nkd1
3.0 2.0 1.0
Mt3
3.0 2.0 1.0
Mt4
3.0 2.0 1.0
tumor presence-associated
Sox4
3.0 2.0 1.0 0.0 0.0
Spock2
4.0 3.0 2.0 1.0
Ier3
3.0 2.0 1.0
Wfdc18
4.0 3.0 2.0 1.0
Marcksl1
3.0 2.0 1.0
Phlda1
3.0 2.0 1.0
Axin2
3.0 2.0 1.0
tumor-unspecific
Prdx1
4.0 3.0 2.0 1.0
Hes6
3.0 2.0 1.0 0.0 0.0
Ppp1r14b
3.0 2.0 1.0
Hsp90ab1
4.0 3.0 2.0 1.0

#### Fig. S3

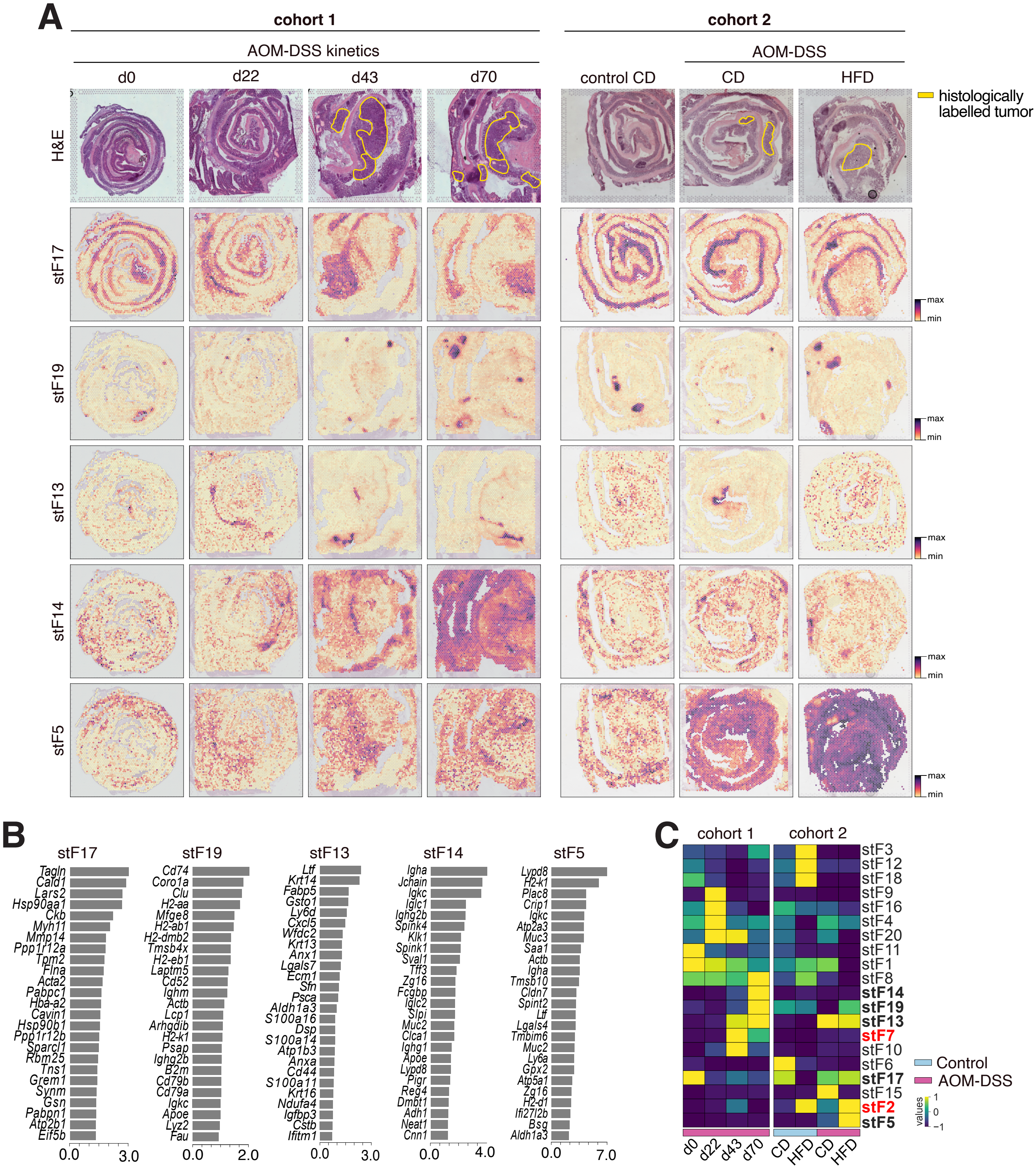


A
cohort 1
AOM-DSS kinetics
d0
d22
d43
d70
cohort 2
control CD
AOM-DSS
CD
HFD
histologically labelled tumor
H&E
stF17
max
min
stF19
max
min
stF13
max
min
stF14
max
min
stF5
max
min
B
stF17
Tagln
Cald1
Lars2
Hsp90aa1
Ckb
Myh11
Mmp14
Ppp1r12a
Tpm2
Flna
Acta2
Pabpc1
Hba-a2
Cavin1
Hsp90b1
Ppp1r12b
Sparcl1
Rbm25
Tns1
Grem1
Synm
Gsn
Pabpn1
Atp2b1
Eif5b
0.0
3.0
stF19
Cd74
Coro1a
Clu
H2-aa
Mfge8
H2-ab1
H2-dmb2
Tmsb4x
H2-eb1
Laptm5
Cd52
Ighm
Actb
Lcp1
Arhgdib
H2-k1
Psap
Ighg2b
B2m
Cd79b
Cd79a
Igkc
Apoe
Lyz2
Fau
0.0
2.0
stF13
Ltf
Krt14
Fabp5
Gsto1
Ly6d
Cxcl5
Wfdc2
Krt13
Anx1
Lgals7
Ecm1
Sfn
Psca
Aldh1a3
S100a16
Dsp
S100a14
Atp1b3
Anxa
Cd44
S100a11
Krt16
Ndufa4
Igfbp3
Cstb
Ifitm1
0.0
3.0
stF14
Igha
Jchain
Igkc
Iglc1
Ighg2b
Spink4
Klk1
Spink1
Sval1
Tff3
Zg16
Fcgbp
Iglc2
Slpi
Muc2
Clca1
Ighg1
Apoe
Lypd8
Pigr
Reg4
Dmbt1
Adh1
Neat1
Cnn1
0.0
4.0
stF5
Lypd8
H2-k1
Plac8
Crip1
Igkc
Atp2a3
Muc3
Saa1
Actb
Igha
Tmsb10
Cldn7
Spint2
Ltf
Lgals4
Tmbim6
Muc2
Ly6a
Gpx2
Atp5a1
Zg16
H2-d1
Ifi27l2b
Bsg
Aldh1a3
0.0
7.0
C
cohort 1
cohort 2
stF3
stF12
stF18
stF9
stF16
stF4
stF20
stF11
stF1
stF8
stF14
stF19
stF13
stF7
stF10
stF6
stF17
stF15
stF2
stF5
d0
d22
d43
d70
CD
HFD
CD
HFD
Control
AOM-DSS
values
1
0
−1

#### Fig. S6

**A**

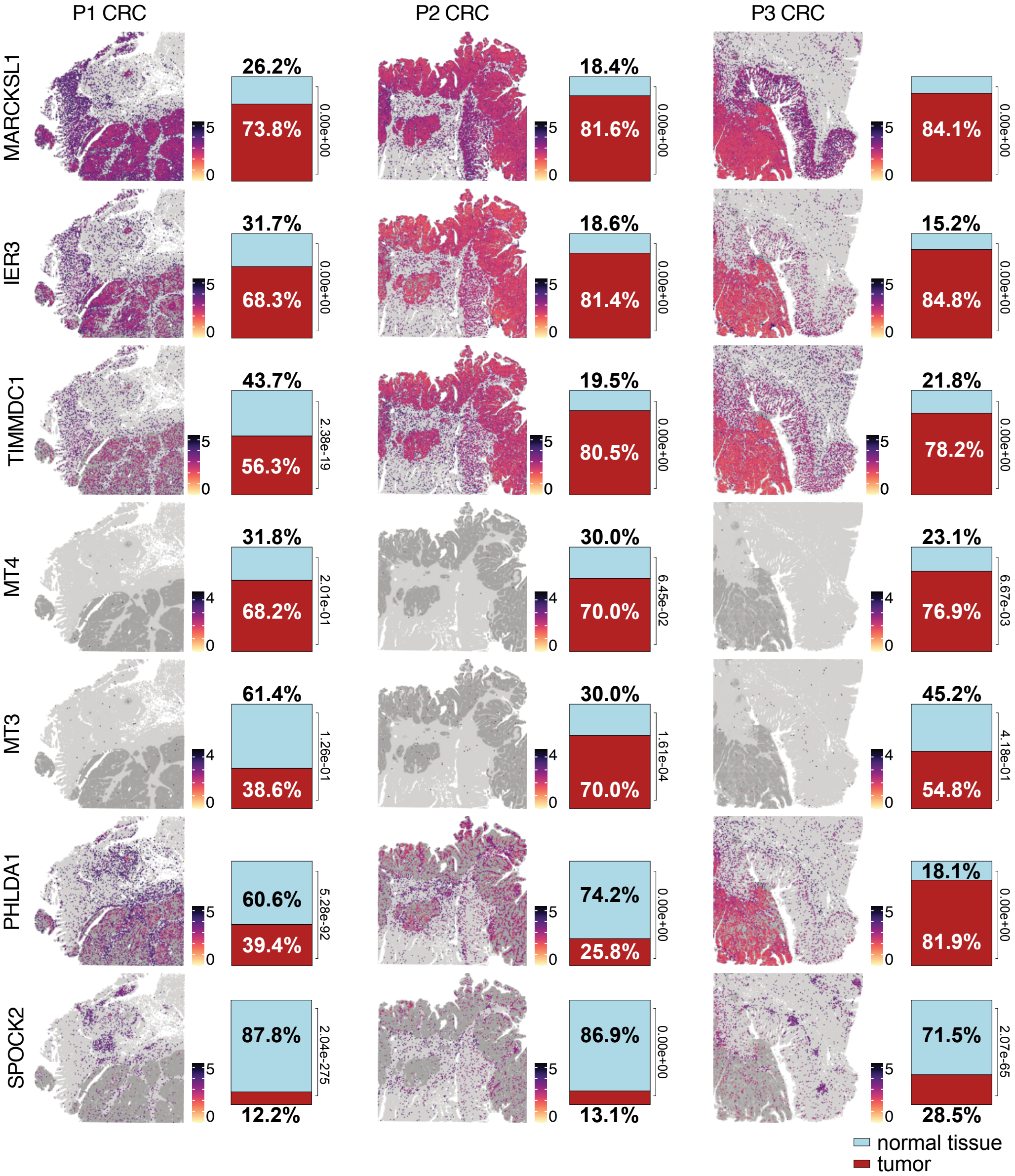

P1 CRC
P2 CRC
P3 CRC
MARCKSL1
5
0
26.2%
73.8%
0.00e+00
5
0
18.4%
81.6%
0.00e+00
5
0
84.1%
0.00e+00
IER3
5
0
31.7%
68.3%
0.00e+00
5
0
18.6%
81.4%
0.00e+00
5
0
15.2%
84.8%
0.00e+00
TIMMDC1
5
0
43.7%
56.3%
2.38e-19
5
0
19.5%
80.5%
0.00e+00
5
0
21.8%
78.2%
0.00e+00
MT4
4
0
31.8%
68.2%
2.01e-01
4
0
30.0%
70.0%
6.45e-02
4
0
23.1%
76.9%
6.67e-03
MT3
4
0
61.4%
38.6%
1.26e-01
4
0
30.0%
70.0%
1.61e-04
4
0
45.2%
54.8%
4.18e-01
PHLDA1
5
0
60.6%
39.4%
5.28e-92
5
0
74.2%
25.8%
0.00e+00
5
0
18.1%
81.9%
0.00e+00
SPOCK2
5
0
87.8%
12.2%
2.04e-275
5
0
86.9%
13.1%
0.00e+00
5
0
71.5%
28.5%
2.07e-65
normal tissue
tumor


**B**

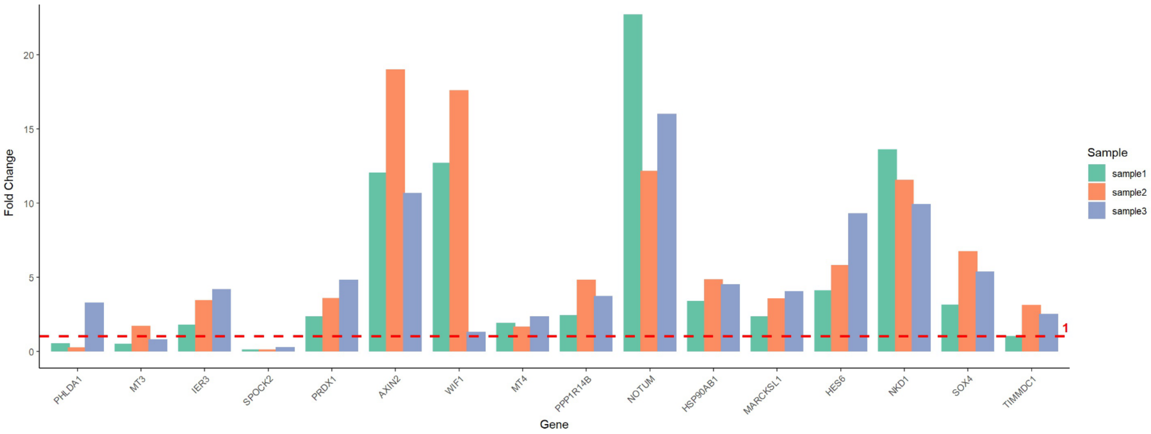

Fold Change
0
5
10
15
20
1
PHLDA1
MT3
IER3
SPOCK2
PRDX1
AXIN2
WIF1
MT4
PPP1R14B
NOTUM
HSP90AB1
MARCKSL1
HES6
NKD1
SOX4
TIMMDC1
Gene
Sample
sample1
sample2
sample3

#### Fig. S7

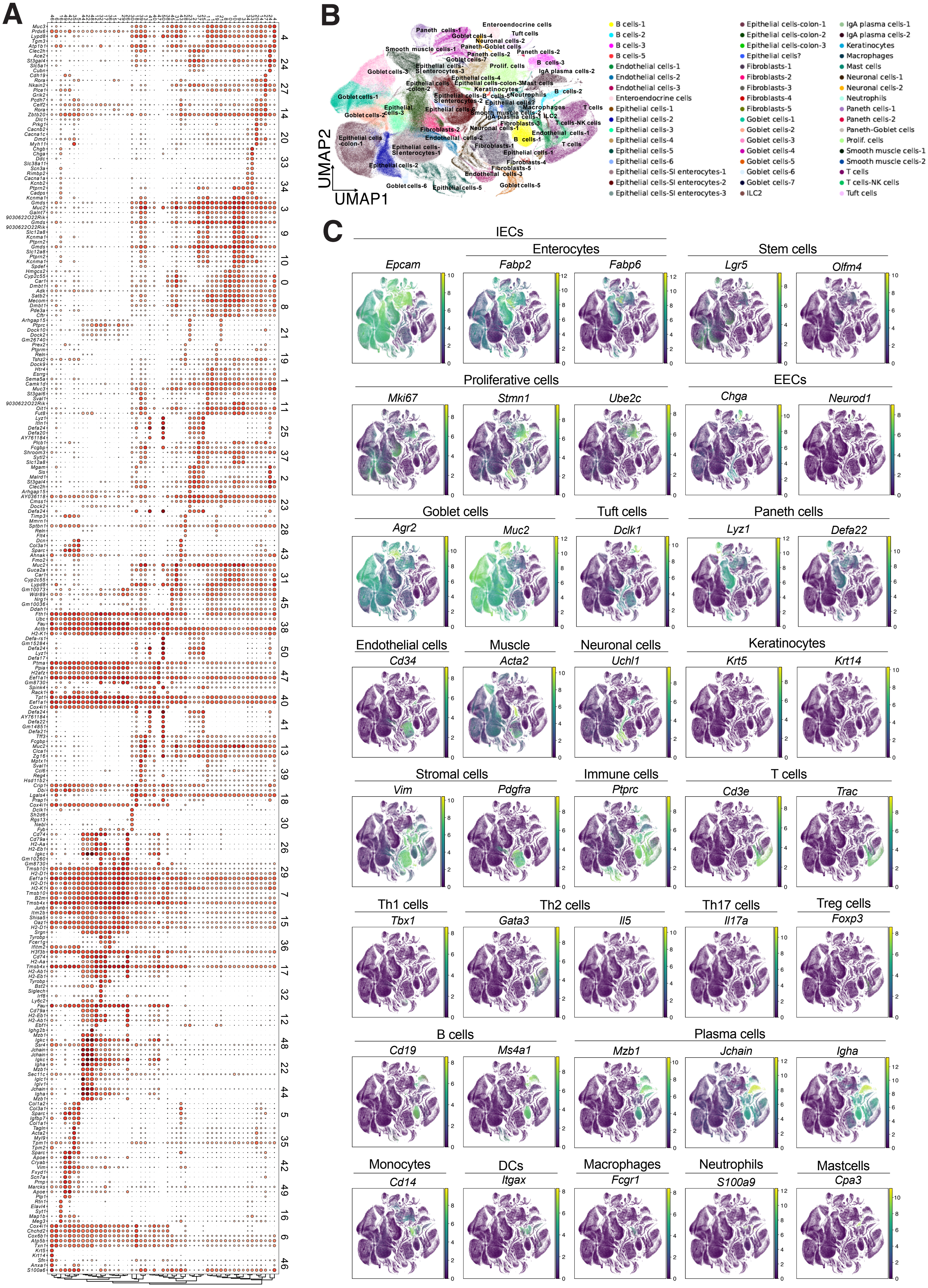

A
46 6 16 49 42 35 5 44 22 48 12 32 17 36 15 7 29 26 30 18 39 13 41 40 47 50 38 45 31 43 28 23 2 37 25 11 1 19 21 8 0 10 9 3 34 33 20 14 27 24 4
Muc3
Prdx6
Lypd8
Tgm3
Atp1b1
4
Clec2h
Ace2
St3gal4
Slc5a1
Cubn
24
Cdh19
Rora
Nkain2
Plce1
Grik2
27
Pcdh7
Celf2
Rora
Zbtb20
Dlc1
14
Prkg1
Cacnb2
Cacna1c
Dmd
Myh11
20
Chgb
Chga
Ddc
Slc38a11
Scn3a
33
Rimbp2
Cacna1a
Kcnb2
Ptprn2
Cadps
34
Kcnma1
Gmds
Muc2
Galnt7
9030622O22Rik
3
Gmds
9030622O22Rik
Slc12a8
Kcnma1
Ptprn2
9
Gmds
Slc12a8
Ptprn2
Kcnma1
Spdef
10
Hmgcs2
Cyp2c55
Car1
Dmbt1
Adk
0
Satb2
Mecom
Dmbt1
Pde3a
Cftr
8
Arhgap15
Ptprc
Dock10
Dock2
Gm26740
21
Prex2
Ptprm
Reln
Tshz2
Dock9
19
Htr4
Esrrg
Sema5a
Camk1d
Muc3
1
St3gal6
Sval1
9030622O22Rik
Oit1
Fut8
11
Lyz1
Itln1
Defa24
Defa20
AY761184
25
Plcb1
Fcgbp
Shroom3
Sytl2
Slc12a8
37
Mgam
Sis
Malrd1
St3gal4
Clec2h
2
Arhgap15
AY036118
Cmss1
Dock2
Defa24
23
Timp3
Mmrn1
Sptbn1
Reln
Flt4
28
Dcn
Col3a1
Sparc
Ahnak
Fmo2
43
Muc2
Guca2a
Car1
Cyp2c55
Lypd8
31
Gm10073
Wdr89
Nrg1
Gm10036
Ddah1
45
Fth1
Ubc
Fau
Actb
H2-K1
38
Defa-rs1
Gm15284
Defa24
Lyz1
Defa17
50
Ptma
Ppia
H2afz
Eef1a1
Gm8730
47
Spink4
Rack1
Tpt1
Eef1a1
Cox4i1
40
Defa24
AY761184
Defa22
Gm14851
Defa21
41
Tff3
Fcgbp
Muc2
Clca1
Zg16
13
Mptx1
Sval1
Ccl6
Reg4
Hsd11b2
39
Crip1
Dbi
Lgals4
Prap1
Cox4i1
18
Dclk1
Sh2d6
Rgs13
Nebl
Fyb
30
Cd74
Cd79a
H2-Aa
H2-Eb1
Igkc
26
Gm10260
Gm8730
Tmsb10
H2-D1
Eef1a1
29
H2-D1
H2-K1
Tmsb10
B2m
Tmsb4x
7
Junb
Itm2b
Shisa5
Oaz1
H2-D1
15
Srgn
Tyrobp
Fcer1g
Ifitm2
H3f3b
36
Cd74
H2-Aa
Tmsb4x
H2-Ab1
H2-Eb1
17
Tyrobp
Bst2
Siglech
Irf8
Ly6c2
32
Fau
Cd79a
H2-Eb1
H2-Ab1
Ebf1
12
Ighg2b
Mzb1
Igkc
Ssr4
Jchain
48
Jchain
Igkc
Igha
Mzb1
Sec11c
22
Iglc1
Iglv1
Jchain
Igha
Mzb1
44
Col1a2
Col3a1
Sparc
Igfbp7
Col1a1
5
Tagln
Acta2
Myl9
Tpm1
Tpm2
35
Sparc
Apoe
Cryab
Vim
Fxyd1
42
Scn7a
Prnp
Marcks
Apoe
Plp1
49
Rtn1
Elavl4
Syt1
Map1b
Meg3
16
Cox4i1
Chchd2
Cox6b1
Atp5b
Txn1
6
Krt5
Krt14
Sfn
Anxa1
S100a6
46
B
UMAP2
UMAP1
Paneth cells-1
Enteroendocrine cells
Goblet cells-4
Tuft cells
Neuronal cells-2
Smooth muscle cells-1
Paneth-Goblet cells
Paneth cells-2
Paneth cells-2
Goblet cells-7
B cells-3
Goblet cells-3
Epithelial cells-SI enterocytes-3
Prolif. cells
IgA plasma cells-2
Epithelial cells-4
Epithelial cells-colon-2
Epithelial cells-colon-3
Mast cells
Keratinocytes
B cells-2
Goblet cells-1
Epithelial cells-SI enterocytes-2
B cells-5
Neutrophils
Epithelial cells?
Epithelial cells-3
Epithelial cells-6
Macrophages
T cells
Goblet cells-2
Smooth muscle cells-2
IgA plasma cells-1
ILC2
Fibroblasts-3
T cells-NK cells
Fibroblasts-2
Neuronal cells-1
Endothelial cells-1
Epithelial cells-colon-1
Endothelial cells-2
B cells-1
Epithelial cells-SI enterocytes-1
Fibroblasts-1
T cells
Epithelial cells-1
Epithelial cells-2
Fibroblasts-4
Fibroblasts-5
Endothelial cells-3
Goblet cells-6
Epithelial cells-5
Goblet cells-5
B cells-1
B cells-2
B cells-3
B cells-5
Endothelial cells-1
Endothelial cells-2
Endothelial cells-3
Enteroendocrine cells
Epithelial cells-1
Epithelial cells-2
Epithelial cells-3
Epithelial cells-4
Epithelial cells-5
Epithelial cells-6
Epithelial cells-SI enterocytes-1
Epithelial cells-SI enterocytes-2
Epithelial cells-SI enterocytes-3
Epithelial cells-colon-1
Epithelial cells-colon-2
Epithelial cells-colon-3
Epithelial cells?
Fibroblasts-1
Fibroblasts-2
Fibroblasts-3
Fibroblasts-4
Fibroblasts-5
Goblet cells-1
Goblet cells-2
Goblet cells-3
Goblet cells-4
Goblet cells-5
Goblet cells-6
Goblet cells-7
ILC2
IgA plasma cells-1
IgA plasma cells-2
Keratinocytes
Macrophages
Mast cells
Neuronal cells-1
Neuronal cells-2
Neutrophils
Paneth cells-1
Paneth cells-2
Paneth-Goblet cells
Prolif. cells
Smooth muscle cells-1
Smooth muscle cells-2
T cells
T cells-NK cells
Tuft cells
C
IECs
Epcam
10 8 6 4 2 0
Enterocytes
Fabp2
12 10 8 6 4 2 0
Fabp6
12 10 8 6 4 2 0
Stem cells
Lgr5
8 6 4 2 0
Olfm4
10 8 6 4 2 0
Proliferative cells
Mki67
8 6 4 2 0
Stmn1
8 6 4 2 0
Ube2c
8 6 4 2 0
EECs
Chga
10 8 6 4 2 0
Neurod1
8 6 4 2 0
Goblet cells
Agr2
10 8 6 4 2 0
Muc2
12 10 8 6 4 2 0
Tuft cells
Dclk1
10 8 6 4 2 0
Paneth cells
Lyz1
12 10 8 6 4 2 0
Defa22
10 8 6 4 2 0
Endothelial cells
Cd34
8 6 4 2 0
Muscle
Acta2
10 8 6 4 2 0
Neuronal cells
Uchl1
8 6 4 2 0
Keratinocytes
Krt5
8 6 4 2 0
Krt14
10 8 6 4 2 0
Stromal cells
Vim
10 8 6 4 2 0
Pdgfra
8 6 4 2 0
Immune cells
Ptprc
8 6 4 2 0
T cells
Cd3e
8 6 4 2 0
Trac
8 6 4 2 0
Th1 cells
Tbx1
8 6 4 2 0
Th2 cells
Gata3
8 6 4 2 0
Il5
10 8 6 4 2 0
Th17 cells
Il17a
10 8 6 4 2 0
Treg cells
Foxp3
8 6 4 2 0
B cells
Cd19
8 6 4 2 0
Ms4a1
8 6 4 2 0
Plasma cells
Mzb1
10 8 6 4 2 0
Jchain
12 10 8 6 4 2 0
Igha
12 10 8 6 4 2 0
Monocytes
Cd14
8 6 4 2 0
DCs
Itgax
8 6 4 2 0
Macrophages
Fcgr1
8 6 4 2 0
Neutrophils
S100a9
12 10 8 6 4 2 0
Mastcells
Cpa3
10 8 6 4 2 0

#### Fig. S8

**A**

Co-localization within whole tissue under tumorigenic conditions

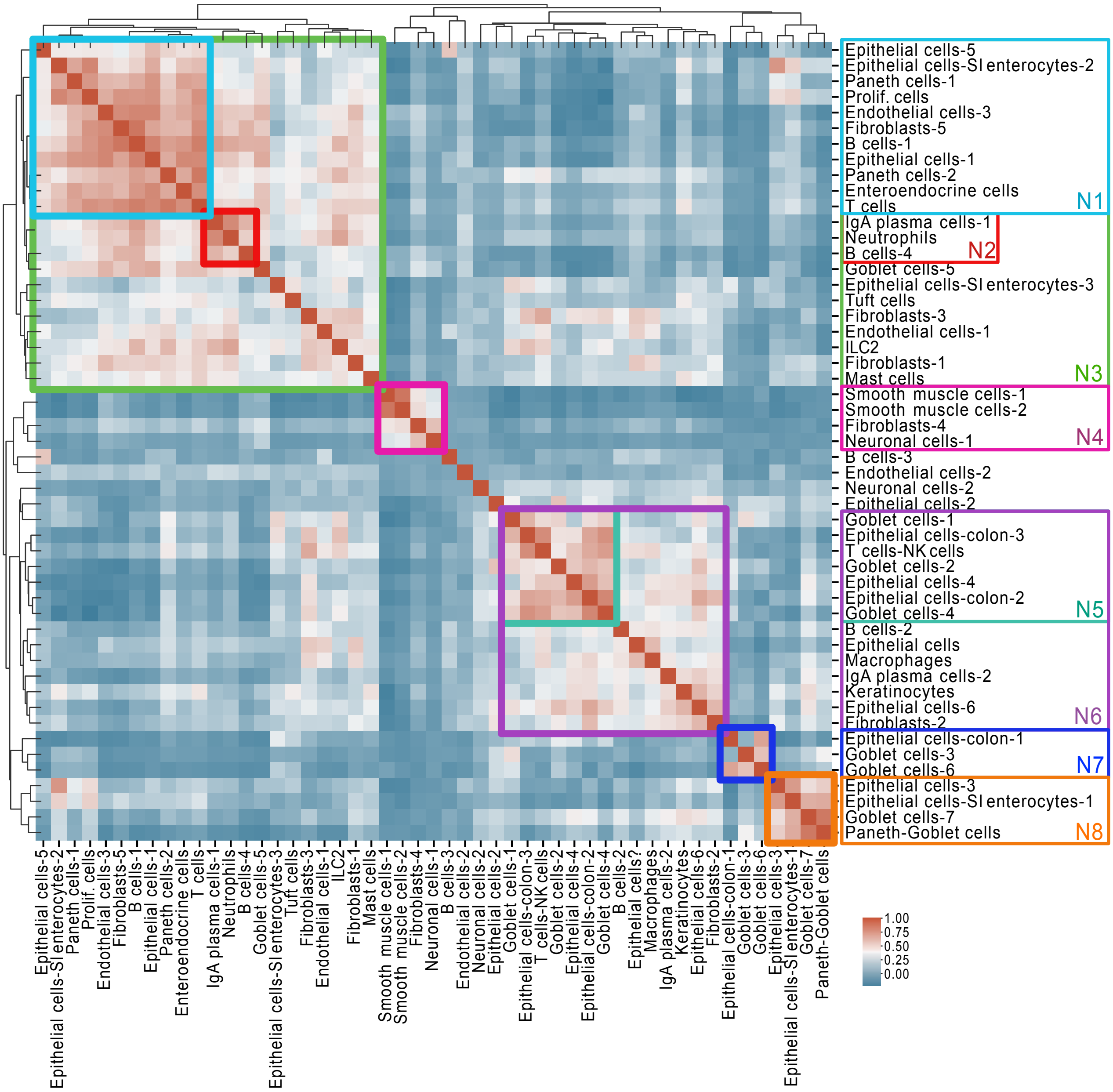

#### Fig. S9

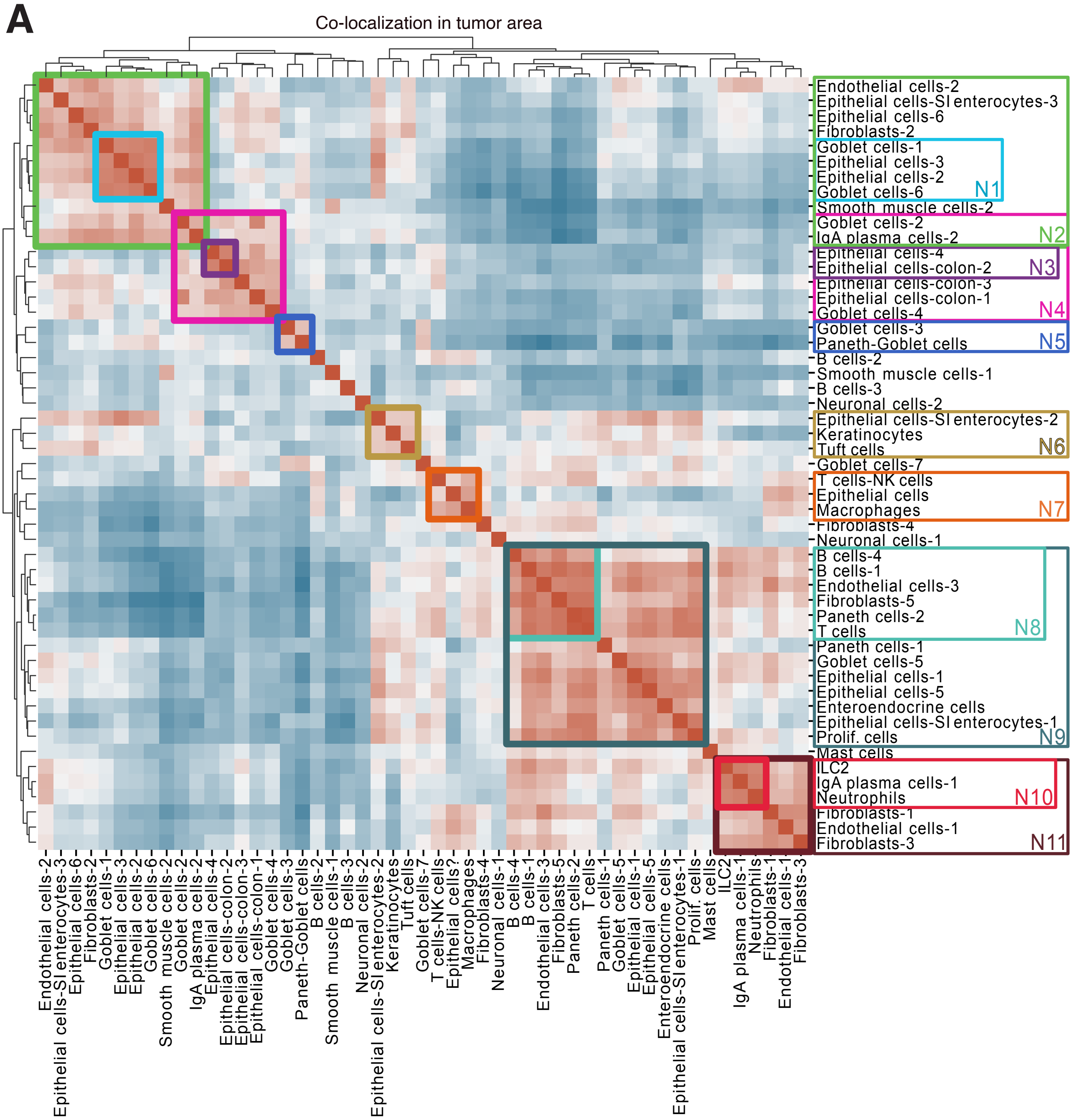

A
Co-localization in tumor area
Endothelial cells-2
Epithelial cells-SI enterocytes-3
Epithelial cells-6
Fibroblasts-2
Goblet cells-1
Epithelial cells-3
Epithelial cells-2
Goblet cells-6
N1
Smooth muscle cells-2
Goblet cells-2
IgA plasma cells-2
N2
Epithelial cells-4
Epithelial cells-colon-2
N3
Epithelial cells-colon-3
Epithelial cells-colon-1
Goblet cells-4
N4
Goblet cells-3
Paneth-Goblet cells
N5
B cells-2
Smooth muscle cells-1
B cells-3
Neuronal cells-2
Epithelial cells-SI enterocytes-2
Keratinocytes
Tuft cells
N6
Goblet cells-7
T cells-NK cells
Epithelial cells
Macrophages
N7
Fibroblasts-4
Neuronal cells-1
B cells-4
B cells-1
Endothelial cells-3
Fibroblasts-5
Paneth cells-2
T cells
N8
Paneth cells-1
Goblet cells-5
Epithelial cells-1
Epithelial cells-5
Enteroendocrine cells
Epithelial cells-SI enterocytes-1
Prolif. cells
N9
Mast cells
ILC2
IgA plasma cells-1
Neutrophils
N10
Fibroblasts-1
Endothelial cells-1
Fibroblasts-3
N11
Endothelial cells-2
Epithelial cells-SI enterocytes-3
Epithelial cells-6
Fibroblasts-2
Goblet cells-1
Epithelial cells-3
Epithelial cells-2
Goblet cells-6
Smooth muscle cells-2
Goblet cells-2
IgA plasma cells-2
Epithelial cells-4
Epithelial cells-colon-2
Epithelial cells-colon-3
Epithelial cells-colon-1
Goblet cells-4
Goblet cells-3
Paneth-Goblet cells
B cells-2
Smooth muscle cells-1
B cells-3
Neuronal cells-2
Epithelial cells-SI enterocytes-2
Keratinocytes
Tuft cells
Goblet cells-7
T cells-NK cells
Epithelial cells?
Macrophages
Fibroblasts-4
Neuronal cells-1
B cells-4
B cells-1
Endothelial cells-3
Fibroblasts-5
Paneth cells-2
T cells
Paneth cells-1
Goblet cells-5
Epithelial cells-1
Epithelial cells-5
Enteroendocrine cells
Epithelial cells-SI enterocytes-1
Prolif. cells
Mast cells
ILC2
IgA plasma cells-1
Neutrophils
Fibroblasts-1
Endothelial cells-1
Fibroblasts-3
