## Supplementary Table S1 for "Spatial mapping of colorectal cancer reveals conserved epithelial programs and immune niche architecture"

### Tables

#### Table S1. Cluster annotation ST cohort 1.

| Cluster | Annotation | Marker genes |
| --- | --- | --- |
| Cluster 0 | Distal epithelial cells (IECs) and lamina propria (LP) | *Car4, Aqp8* |
| Cluster 1 | Tumor-associated | *Spock2, Saa3, Mmp7*, *Mmp13,* and its spatial expression in histological labelled tumor areas |
| Cluster 2 | Deep crypt secretory cells (DCS cells) | *Reg4, Oit1, B3gnt7, Cela1,* and its spatial expression in the crypt base |
| Cluster 3 | Muscle | *Tagln, Myh11* |
| Cluster 4 | Goblet cells | *Muc2, Agr2* |
| Cluster 5 | Proximal enterocytes | *Cyp2c55, Slc51a* |
| Cluster 6 | Mixed | *Atp1a2, Mir99ahg, Mmp14, Plp1, Ifgbp5* |
| Cluster 7 | Plasma cells | *Jchain, Igha, Ighg1*, *Ighg2b* |
| Cluster 8 | Smooth muscle | *Actg2, Myl9* |
| Cluster 9 | Enteric neurons | *Vip, Uchl1* |
| Cluster 10 | Erythrocytes | *Hba-a2, Hba-a1, Hbb-bs, Hbb-bt* |
| Cluster 11 | “keratinized” | *Krt5, Krt14*, *Krt6a, Krt13* |
| Cluster 12 | Tertiary lymphoid structures (TLS) | *Clu, Cd79a, Ighm* |
| Cluster 13 | Stromal cells | *Col1a1, Col1a2*, *Timp1* |
