## Supplementary Table S2 for "Spatial mapping of colorectal cancer reveals conserved epithelial programs and immune niche architecture"

### Table S2. Cluster annotation ST cohort 2.

| Cluster | Annotation | Marker genes |
| --- | --- | --- |
| Cluster 0 | Mixed IECs | *Mptx1, Agr2, Igha, B3gnt7, Klk1, Tgm3* |
| Cluster 1 | Tumor-associated | *Spock2, Wif1, Defa24,* and its spatial expression in histological labelled tumor areas |
| Cluster 2 | Muscle | *Tagln, Myh11* |
| Cluster 3 | Proximal IECs | *Cyp2c55, Slc51a, Reg3b* |
| Cluster 4 | TLS | *Clu, Cd74, Ighg* |
| Cluster 5 | “keratinized” | *Krt5, Krt14, Krt6a, Krt6b* |
| Cluster 6 | Stressed IECs | *Lgals7, Scd1, Cst6, Spink5* |
| Cluster 7 | Muscle | *Acta1, Myh1, Ckm* |
| Cluster 8 | Mixed | *Trim12c, Mir99ahg, Saa1* |
