## Supplementary Table S3 for "Spatial mapping of colorectal cancer reveals conserved epithelial programs and immune niche architecture"

### Table S3. Cluster annotation scRNAseq.

| ***Ptprc***$^{+}$ **immune cells** | | |
| --- | --- | --- |
| **Cluster** | **Annotation** | **Marker genes** |
| Cluster 0 | B cells | *Cd79, Ebf1, Ighm* |
| Cluster 6, 19, 22 | Plasma cells | *Jchain, Mzb1* |
| Cluster 2, 7 | T cells | *Cd3g, Cd3d, Trbc2* |
| Cluster 4, 11 | Myeloid cells | *Itgax, Fcer1g* |
| Cluster 13 | Neutrophils | *S100a9, G0s2, Cebpb, Srgn* |
| Cluster 18 | Mast cells | *Cpa3, Gzmb* |
| Cluster 10 | ILC2 | *Gata3, Rora* |
| ***Epcam***$^{+}$ **IECs** | | |
| **Cluster** | **Annotation** | **Marker genes** |
| Cluster 17 | Keratinocyte-like | *Krt14* |
| Cluster 21 | Tuft cells | *Dclk1* |
| Cluster 20 | Enteroendocrine cells (EECs) | *Tph1* |
| Cluster 3 | Differentiated IECs | *Epcam, Cldn7* |
| Cluster 12 | Goblet cells | *Muc2, Agr2* |
| ***Ptprc***$^{-}$ ***Epcam***$^{-}$ ***stromal cells*** | | |
| **Cluster** | **Annotation** | **Marker genes** |
| Cluster 14, 16 | Endothelial cells | *Flt4, Cavin2* |
| Cluster 9 | Myofibroblasts | *Acta2, Myh11* |
| Cluster 1, 5, 8, 15 | Fibroblasts-like stroma | *Gja1, Dpt, and Dcn* |
