## Supplementary Table S4 for "Spatial mapping of colorectal cancer reveals conserved epithelial programs and immune niche architecture"

### Table S4. Composition of diets.

| | |
|---|---|
| **Chow diet (“Rat/Mouse – Maintenance”, ssniff Spezialdiäten GmbH)** | |
| **Energy** | |
| Gross energy | 16.2 MJ/kg |
| Metabolizable energy | 13.5 MJ/kg |
| Fat | 9 kJ% |
| Protein | 24 kJ% |
| Carbohydrates | 57 kJ% |
| **Crude nutrients [%]** | |
| Crude protein (N x 6.25) | 19.0 |
| Crude fat | 3.3 |
| Crude fibre | 4.9 |
| Crude ash | 6.4 |
| Starch | 35.2 |
| Sugar | 5.3 |
| N free extracts | 54.2 |
| **High-fat diet for rodents with lard (& soybean oil)<br>(D12492, ssniff Spezialdiäten GmbH)** | |
| **Energy** | |
| Gross energy | 25.0 MJ/kg |
| Metabolizable energy | 21.6 MJ/kg |
| Fat | 60 kJ% |
| Protein | 20 kJ% |
| Carbohydrates | 20 kJ% |
| **Crude nutrients [%]** | |
| Crude protein (N x 6.25) | 24.4 |
| Crude fat | 34.6 |
| Crude fibre | 6.0 |
| Crude ash | 5.3 |
| Starch | 0.1 |
| Sugar | 9.4 |
| N free extracts | 26.3 |
| **Low-fat control diet for rodents with lard (& soybean oil)<br>(D12450J, ssniff Spezialdiäten GmbH)** | |
| **Energy** | |
| Gross energy | 17.9 MJ/kg |
| Metabolizable energy | 15.2 MJ/kg |
| Fat | 10 kJ% |

| | |
| --- | --- |
| Protein | 20 kJ% |
| Carbohydrates | 70 kJ% |
| **Crude nutrients [%]** | |
| Crude protein (N x 6.25) | 18.2 |
| Crude fat | 4.1 |
| Crude fibre | 5.0 |
| Crude ash | 5.3 |
| Starch | 43.5 |
| Sugar | 6.8 |
| N free extracts | 63.0 |

2
