## Supplementary Table S5 for "Spatial mapping of colorectal cancer reveals conserved epithelial programs and immune niche architecture"

### Table S5. List of antibodies.

| Antibody | Catalogue number | Company |
| --- | --- | --- |
| TER-119 (Pacific Blue) | 13-5921-82 | eBioscience |
| CD45.2 (PE/Cy7) | 109830 | Biolegend |
| EpCAM (FITC) | 118208 | Biolegend |
